# The emergence of independence among ancestry junctions in admixed genomes

**DOI:** 10.64898/2026.12.18.775350

**Authors:** Shirin Nataneli, Roshni A. Patel, Jazlyn A. Mooney

## Abstract

Admixture generates ancestry junctions that mark transitions between chromosomal segments of different ancestral origin. Although models of ancestry structure often assume independence, junctions can share transmission histories that generate associations among them. Here, we develop a theoretical framework to describe how associations between junctions originate, persist, and contribute to junction-count variance among haplotypes under neutral Wright–Fisher dynamics. We derive the expected junction-count variance under independence and use forward-time simulations to evaluate how covariance between junction pairs alters this expectation. Junction covariance can remain detectable for many generations and decays with both genomic distance and time since pair formation. Its net contribution explains much of the discrepancy between observed junction-count variance and predictions assuming independence, demonstrating that pairwise associations can collectively shape variation among haplotypes. Covariance also depends on population size and evolutionary time, with the largest departures from independence occurring in the generations immediately following admixture. Together, our results establish that independence is not an intrinsic property of ancestry junctions, but an approximation that emerges as associations among them erode over time. Junction associations provide a new source of information about ancestry structure, and a framework for determining when independence is an appropriate assumption in models of admixed genomes.

## Introduction

Admixture combines genetic material from previously differentiated populations, producing a genomic landscape with multiple ancestral origins. As recombination fragments chromosomal segments, ancestry tracts from a single source become progressively shorter. The resulting boundaries between tracts of distinct origin are called ancestry junctions (Fisher, 1949). The distribution of such genomic features preserves information about the history and structure of admixed populations (Pool and Nielsen, 2009; Gravel *et al*., 2011; Liang and Nielsen, 2014).

From the earliest developments of tract and junction theory, researchers have used their dynamics to reconstruct otherwise unknown aspects of population history. Early models established the relationship between recombination, ancestry state, and inheritance, with extensions incorporating the probability that loci are identical by descent (IBD) (Fisher, 1949, 1954; Bennett, 1953, 1954; Stam, 1980). In finite admixed populations, the expected number of junctions varies with time since admixture, population size, and genetic map length (Janzen *et al*., 2018). Our previous work expanded this framework to account for heterogeneous recombination landscapes and the erosion of ancestry heterozygosity through genetic drift (Nataneli *et al*., 2026). Building on this foundation, we consider how relationships among junctions develop and persist as they are transmitted through generations.

A newly formed junction occurs on a single haplotype and thereafter follows dynamics analogous to those of a neutral genetic variant in a finite population (Fisher, 1930; Wright, 1931). Genetic drift determines its representation among haplotypes in subsequent generations, and under Wright–Fisher dynamics, the junction may be lost, remain polymorphic, or eventually reach fixation.

The junction count of a sampled haplotype reflects the combined fates of junctions formed over multiple generations. Aggregating across birth cohorts gives the expected junction count, regardless of any associations among junctions. The variance, however, depends on whether these associations persist to an appreciable degree after formation (Chapman and Thompson, 2002). Models of recombination and ancestry structure have often relied on assumptions of independence. This approach has its roots in Haldane’s model of crossovers along the chromosome as a Poisson process with a constant average rate (Haldane, 1919). Fisher incorporated this framework into junction theory, where the Poisson model of junctions leads to exponentially distributed ancestry tract lengths (Fisher, 1954).

However, several processes can generate dependence among ancestry junctions. Crossover interference makes nearby crossovers less likely to occur together, while hotspots and coldspots create spatial variation in recombination rates along the genome (McPeek and Speed, 1995; Stapley *et al*., 2017). After formation, pairs of junctions can also remain in linkage disequilibrium (LD) through shared inheritance.

Given the role of admixture in shaping human genetic diversity, the persistence of these associations may have important consequences for demographic inference in admixed populations (Lewontin, 1972; Gopalan *et al*., 2022). Recent admixture has occurred in multiple human populations, including African American, Caribbean, Latin American, and some Southern European populations with ancestry derived from distinct continental sources (Moorjani *et al*., 2011; Gravel *et al*., 2013; Moreno-Estrada *et al*., 2013; Baharian *et al*., 2016; Mooney *et al*., 2018; Dai *et al*., 2020; Mooney *et al*., 2023). To reconstruct these histories, researchers often model ancestry tract lengths using exponential distributions or mixtures of exponentials (Pool and Nielsen, 2009; Gravel *et al*., 2011). However, these lengths can remain correlated, violating the assumption that they are independently distributed (Liang and Nielsen, 2014). Determining when junctions can reasonably be treated as independent is therefore essential for applications of tract-based demographic inference.

Here, we develop a theoretical framework to understand how dependence among ancestry junctions persists and contributes to variation in junction counts across haplotypes. We follow the transmission of a focal junction under neutral Wright–Fisher dynamics and aggregate contributions across birth cohorts to derive the variance expected under independence. We next consider junction pairs that share a transmission history, quantifying LD and its relationship with genomic distance, pair age, and population size. Finally, we assess how net covariance affects total junction-count variance and evaluate when independence provides an adequate approximation across population sizes and evolutionary timescales.

### Theory

We begin with a newly formed ancestry junction evolving under Wright–Fisher dynamics. Its transmission determines whether it persists and, if it does, how its population frequency changes over time. We use these results to aggregate junctions across birth cohorts and derive the expected count and its variance among sampled haplotypes under independence. We then incorporate linkage disequilibrium (LD) between junctions that share transmission histories to quantify its contribution to junction-count variance.

#### Overview and scope

Throughout, we assume a diploid Wright–Fisher population with constant effective size (*N*_*e*_), a single pulse of admixture, random mating after the pulse, and no subsequent migration. Neither local ancestry state nor overall ancestry proportion affects reproductive success.

We focus on a genomic segment *L* of total length |*L*| and one haplotype sampled *G* generations after admixture. Generations are indexed forward from admixture as *g* = 0, 1, …, *G*, with *g* = 0 marking admixture and *g* = *G* the sampling generation.

Two quantities are central to the analysis: the number of junctions carried by a sampled haplotype and the number of haplotypes in the population carrying a particular junction. We use covariance between junction pairs to quantify dependence in their transmission across haplotypes.

A complete summary of the notation used throughout the theoretical framework is provided in Supplementary Table S1.

### The fate of a newly formed ancestry junction

Consider a focal ancestry junction formed by recombination at position *x* in generation *b*. Let *Z*_*g*_(*x*) be the number of population haplotypes carrying the junction in generation *g*, for *g* = *b, b* + 1, …, *G*. The junction is carried by one recombinant haplotype when it forms, so *Z*_*b*_(*x*) = 1. Under the infinite-sites assumption, an identical junction cannot arise independently at position *x*. Thus, all later carriers inherited the junction through the original recombinant lineage.

The resulting junction-carrier dynamics parallel established results for neutral alleles (Gillespie, 2004).

#### The distribution of the junction-carrier count

Suppose that *i* of the 2*N*_*e*_ population haplotypes carry the focal junction in generation *g* − 1. Then *Z*_*g*−1_(*x*) = *i*, and the junction frequency is 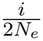. In the next generation, each haplotype independently inherits the junction with this probability. The carrier count therefore follows

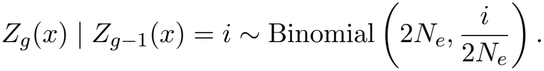

Starting from *Z*_*b*_(*x*) = 1, we iterate this transition *G* − *b* times. If the count reaches zero, the junction has been lost. If it reaches 2*N*_*e*_, the junction has fixed. A count between these values means that the junction remains polymorphic. At the sampling generation, the resulting distribution is P[*Z*_*G*_(*x*) = *j* | *Z*_*b*_(*x*) = 1] for *j* ∈ *{*0, 1, …, 2*N*_*e*_*}*.

#### The expected junction-carrier count

Under the binomial transition, the expected carrier count in generation *g* equals its value in the preceding generation, E[*Z*_*g*_(*x*) | *Z*_*g*−1_(*x*) = *i*] = *i*. Applying the law of total expectation across generations and using the initial condition *Z*_*b*_(*x*) = 1 gives

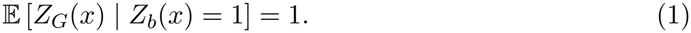

The full derivation is provided in Supplementary Section S1.1.

#### Variance in the junction-carrier count

Although the expected junction-carrier count remains one, its realized value can differ among replicate populations. Conditional on *Z*_*g*−1_(*x*) = *i*, the binomial transition gives 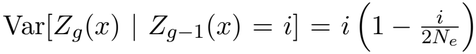. This conditional variance is positive while the junction remains polymorphic and becomes zero upon loss or fixation. Extending the process across generations and using the initial condition *Z*_*b*_(*x*) = 1 gives

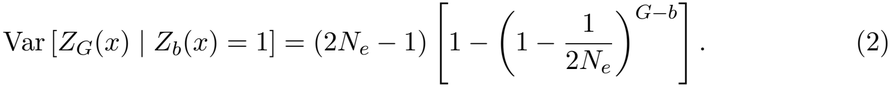

The full derivation is provided in Supplementary Section S1.2.

Equation 2 shows that variation among replicate populations increases with junction age, *G* − *b*. Over successive generations, genetic drift causes carrier counts to diverge among replicate populations. As *G* − *b → ∞*, the junction is eventually either lost or fixed in each replicate population, and the variance approaches 2*N*_*e*_ − 1.

#### Junction loss and persistence

A junction persists until sampling when *Z*_*G*_(*x*) *>* 0. For a junction formed in generation *b*, the probability of persistence is

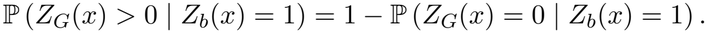

Persistence includes junctions that remain polymorphic and those that reach fixation. A junction with *Z*_*G*_(*x*) = 0 has been lost. The corresponding probabilities of loss, polymorphic persistence, and fixation are given in Supplementary Section S1.3.

#### Ancestry-junction counts in sampled haplotypes

A sampled haplotype can carry ancestry junctions formed in many different generations. We group these junctions by birth cohort to derive the expected junction count at sampling and its variance among haplotypes under the assumption of junction independence.

#### The expected junction count in a sampled haplotype

Let *S*_*b*_ denote the number of ancestry junctions formed on a single haplotype in generation *b*. The expected number of new junctions arising across the population in that generation is therefore 2*N*_*e*_E[*S*_*b*_]. Let *J*_*G*_ be the total number of junctions carried by a haplotype sampled in generation *G*.

Consider a junction at position *x* formed in generation *b*. If *j* haplotypes carry it at sampling, then *Z*_*G*_(*x*) = *j*. A haplotype drawn at random carries the junction with probability 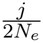. Averaging over the possible values of *Z*_*G*_(*x*) gives

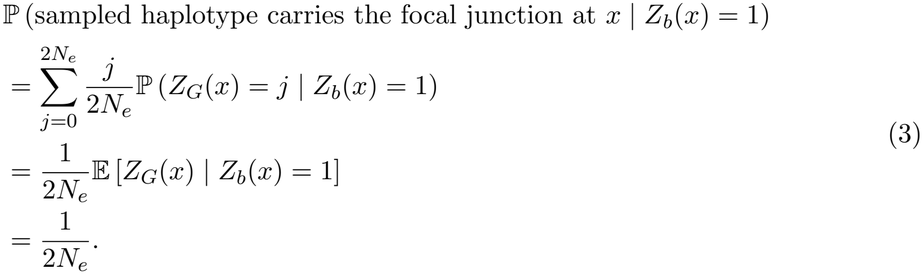

Since an average of 2*N*_*e*_E[*S*_*b*_] junctions originate in generation *b*, the expected contribution of this cohort to *J*_*G*_ is

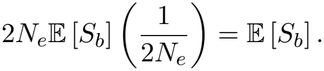

Summing the expected contributions across birth cohorts gives the total expected junction count at sampling,

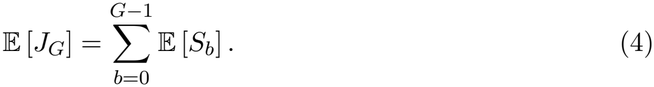

Substituting the previously derived expectation for junction formation under uniform recombination (Nataneli *et al*., 2026) yields

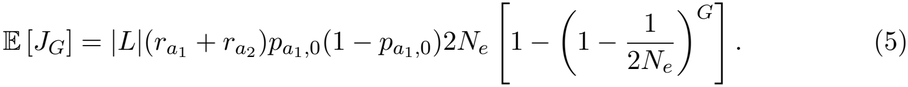

Accounting for junction transmission recovers the earlier result for junction accumulation. Although genetic drift alters the number of haplotypes carrying a junction, the expectation remains constant. Each birth cohort therefore contributes as many junctions per haplotype in expectation at sampling as it did at formation. We next examine how these birth cohorts contribute to variation in junction count among haplotypes.

#### Junction-count variance under independence

Having derived the expected junction count, we now consider variation in this count among haplotypes within a population. For a focal junction at position *x*, define the presence indicator

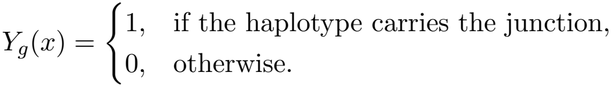

Conditional on *Z*_*G*_(*x*) = *j*, the focal junction has frequency^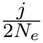^ in the realized population, such that

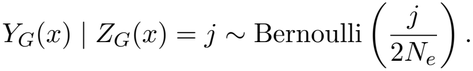

Averaging the variance of this indicator over the possible carrier counts at sampling gives the expected contribution of a junction to within-population variance,

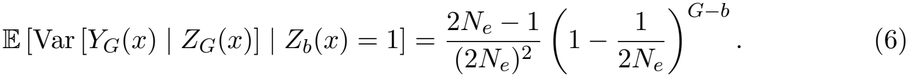

The full derivation is provided in Supplementary Section S1.4. The expected contribution of a junction to within-population variance declines with its age, *G* − *b*, as genetic drift drives junctions towards loss or fixation. Variation among haplotypes arises only from polymorphic junctions.

The calculation above applies to a single junction. To construct a null expectation for total junction-count variance, we assume that the presence indicators of different junctions are independent at sampling and denote this assumption by *I*. Under this assumption, all pairwise covariance terms are zero, and total variance reduces to the sum of individual junction variances.

Given that an average of 2*N*_*e*_E[*S*_*b*_] junctions form in generation *b*, the expected contribution of this cohort to junction-count variance under independence is

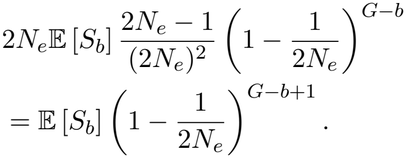

Let *P*_*G*_ denote the realized population in generation *G*. Summing across birth cohorts and averaging across replicate populations gives the expected within-population variance under independence,

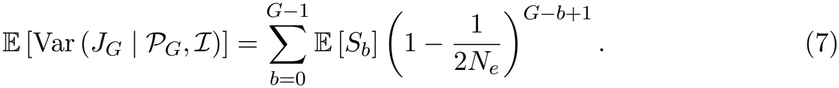

Substituting the expression for E[*S*_*b*_] into Equation 7 gives

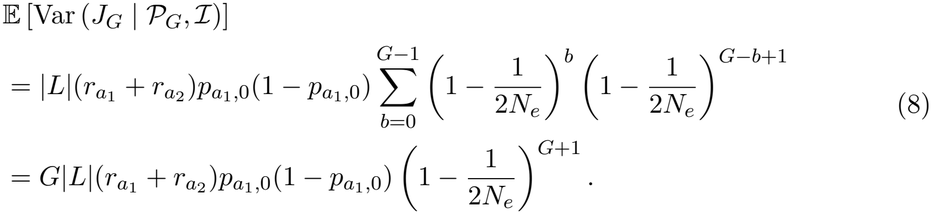

The expected contribution of each birth cohort to variance is independent of birth generation. Although older cohorts contain more junctions at formation, genetic drift has had longer to reduce their contribution to variance. Younger cohorts contain fewer junctions but retain a greater proportion of their initial contribution. These opposing effects result in equal expected contributions across birth cohorts.

Equation 8 therefore provides a null expectation for junction-count variance against which the contribution of associations between junctions can be evaluated.

### Junction dependence and junction-count variance

The null model above excludes covariance between junction pairs. However, the presence of one junction on a haplotype may increase or decrease the probability that it carries another. These associations constitute linkage disequilibrium (LD) between ancestry junctions and can arise from the circumstances of their formation and subsequent transmission.

#### Linkage disequilibrium (LD) between ancestry junctions

Consider two ancestry junctions at positions *x*_1_ and *x*_2_. A haplotype may carry either junction, both junctions, or neither. We measure the association between the presence of these junctions using the standard LD coefficient *D* (Lewontin and Kojima, 1960). *Let Z*_*g*_(*x*_1_, *x*_2_) be the number of population haplotypes carrying both junctions in generation *g*. We define

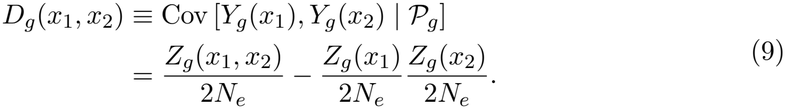

The first term gives the observed frequency of haplotypes carrying both junctions. The second gives the joint frequency expected if their presence were independent. Positive LD indicates that the two junctions occur together more frequently than expected under independence, whereas negative LD indicates that they occur together less frequently. LD is zero when the joint frequency equals the product of the individual junction frequencies, including when either junction is lost or fixed.

The LD established between two junctions depends on when they form and whether they occur on the same haplotype (Figure 1). Junctions formed in the same generation (co-born) may arise on a single haplotype or on different haplotypes. For junctions formed in different generations (cross-generation), the initial association depends on whether the younger junction arises on a haplotype carrying the older junction.

**Figure 1:**
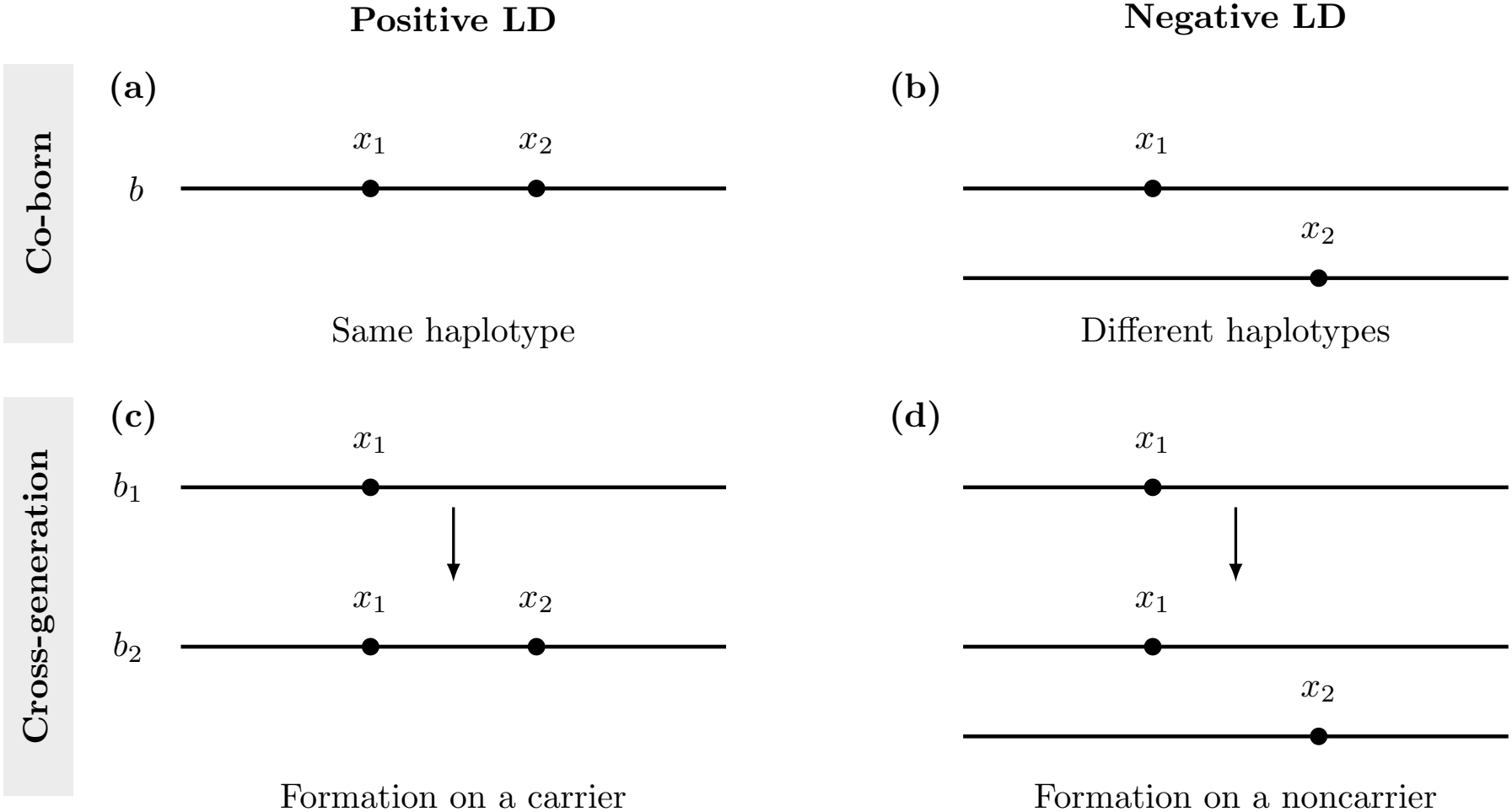
Formation configurations of ancestry junction pairs and their initial linkage disequilibrium (LD). Filled circles mark focal ancestry junctions. Co-born junctions form in the same generation *b*, either on the same haplotype (a) or on different haplotypes (b). Cross-generation junctions form in different generations, with the younger junction at *x*_2_ arising in generation *b*_2_ *> b*_1_ on either a carrier (c) or a noncarrier (d) of the older junction at *x*_1_. The left and right columns illustrate configurations that establish positive and negative LD, respectively, assuming the older junction remains polymorphic when the younger junction forms.

When a newly formed junction arises on a haplotype carrying another polymorphic junction, their joint frequency exceeds that expected under independence, establishing positive LD. Conversely, when junctions occur exclusively on separate haplotypes, their joint frequency is zero despite both being present in the population, establishing negative LD. Negative associations can therefore arise directly from the formation of junctions on different genetic backgrounds. Subsequent recombination can separate junctions that initially occur together or bring together those that originate on different haplotypes.

#### LD between co-born junctions

We first consider two focal junctions at positions *x*_1_ and *x*_2_ that form on the same haplotype in generation *b*. At formation, this is the only haplotype carrying either junction, so

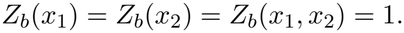

Substituting these values into Equation 9 gives

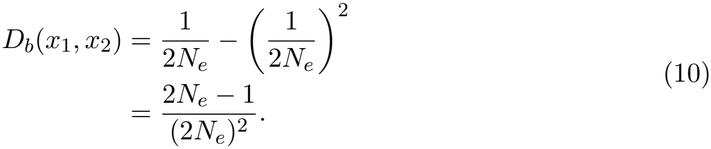

Alternatively, the two junctions may form on different haplotypes within the same generation. Although each junction is present as a single copy, no haplotype carries both at formation. Thus,

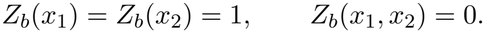

The initial LD in this configuration is

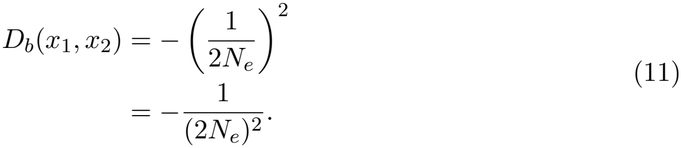

These junctions begin in negative LD. Since each junction initially exists as a single copy, their joint carrier count can only be zero or one, precluding zero LD at formation. Although the magnitude of positive LD is 2*N*_*e*_ − 1 times that of negative LD, the relative frequency of the two configurations determines their combined contribution to junction-count variance at formation.

#### LD between cross-generation junctions

We next consider two junctions formed in different generations. Suppose an older junction forms at position *x*_1_ in generation *b*_1_, followed by a younger junction at position *x*_2_ in generation *b*_2_ *> b*_1_. At the time the younger junction forms, let the older junction be carried by *i* population haplotypes, such that 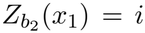. The initial LD depends on whether the younger junction forms on a carrier or a noncarrier of the older junction.

If the younger junction forms on a haplotype carrying the older junction, the resulting carrier counts are

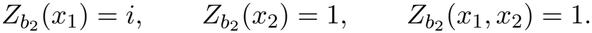

Substituting these values into Equation 9 gives

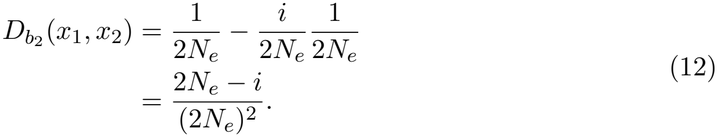

The magnitude of positive LD decreases as the carrier count of the older junction increases. If the older junction has reached fixation (*i* = 2*N*_*e*_), the formation of the younger junction establishes no LD.

Alternatively, the younger junction may form on a haplotype that does not carry the older junction. In this case,

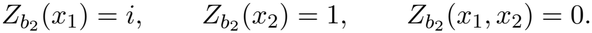

The LD established at formation is

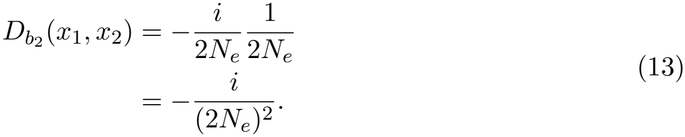

In contrast to formation on a carrier, the magnitude of negative LD increases with the frequency of the older junction. If the older junction has already been lost (*i* = 0), no association can arise between the two junctions.

Unlike co-born junctions, cross-generation pairs do not have a fixed magnitude of initial LD for a given population size. Their associations also reflect the changes in frequency that the older junction has undergone before the younger junction forms.

#### Retention of LD across generations

Regardless of the circumstances under which two junctions form, their subsequent association depends on recombination and genetic drift. Let 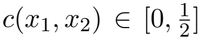 denote the recombination fraction between the two junction positions. Whereas 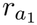 and 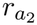 characterize recombination associated with junction formation, *c*(*x*_1_, *x*_2_) describes the probability that recombination separates the inheritance of two genomic positions. At *c*(*x*_1_, *x*_2_) = 0, no recombination occurs between the junctions; at 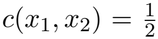, they recombine freely (Hartl and Clark, 2007). Recombination can separate junctions carried on the same haplotype or bring together those carried on different haplotypes, reducing the magnitude of expected LD in either case.

During each generation, recombination reduces the magnitude of expected LD by a factor of 1 − *c*(*x*_1_,*x*_2_), while genetic drift reduces it by a factor of 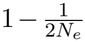. Combining these effects gives

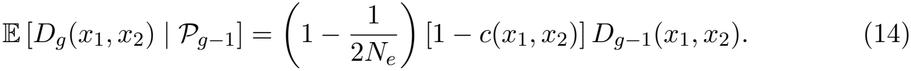

The full derivation is provided in Supplementary Section S1.5.

Let *b*_2_ denote the generation in which both junctions first coexist, with *b*_1_ = *b*_2_ for co-born pairs. Iterating Equation 14 over the *G* − *b*_2_ generations from formation to sampling gives

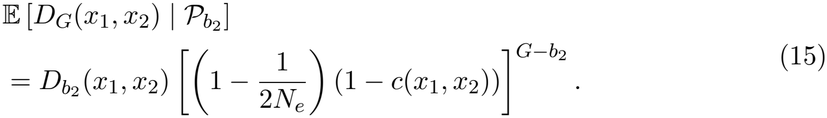

The expected LD remaining at sampling depends on its initial value, the recombination fraction between the junctions, and the time elapsed since pair formation. Both positive and negative LD decay toward zero in expectation, with faster decay at larger recombination fractions and smaller effective population sizes.

#### Pairwise LD and total junction-count variance

The preceding results describe how LD between individual junction pairs changes across generations. To determine how these associations affect junction-count variance, we consider their combined contribution across all pairs in a population. In a realized population *P*_*G*_, let *K* distinct junctions occur at positions *x*_1_, …, *x*_*K*_. The junction count carried by a randomly sampled haplotype can be written as

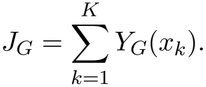

The variance in this count decomposes into the marginal variances of individual junctions and the covariance between distinct junction pairs:

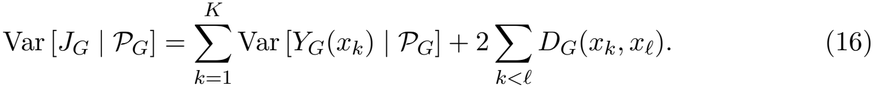

We define the combined contribution of pairwise LD as the net covariance,

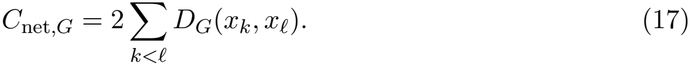

Positive covariance between junctions increases junction-count variance, while negative covariance reduces it. The net effect therefore depends on the frequency and magnitude of positive and negative covariance among junction pairs. If new junctions are equally likely to form on any haplotype, regardless of whether it carries an existing junction, positive and negative LD cancel in expectation at formation. However, the ancestry backgrounds involved in recombination may influence where new junctions arise, potentially disrupting this balance.

To determine how net covariance contributes to departures from the theoretical expectation under independence, we distinguish between the observed total junction-count variance, *V*_obs,*G*_, and the sum of individual junction variances, *V*_marginal,*G*_, in a realized population. Comparing these quantities with the theoretical expectation, 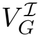 (Equation 8), gives

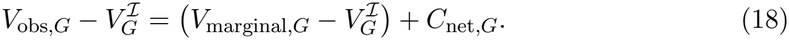

Although we can predict how LD between individual junction pairs changes over time, determining their net contribution to junction-count variance requires accounting for the formation and persistence of both positive and negative associations across the population. We therefore use simulations to quantify net covariance and assess its role in departures from the theoretical expectation under independence.

## Methods

### Forward-time simulations

To investigate junction interactions, we ran forward-time simulations in SLiM 5.2 (Haller *et al*., 2026) with tree-sequence recording enabled (Haller *et al*., 2019). Simulations modeled a 250 Mb chromosome, approximately the length of human chromosome 1 in GRCh38, with a recombination rate of 10^−8^ per base pair per generation. We simulated three constant population sizes, *N* = 140, 1,400, and 14,000, under a neutral, diploid Wright-Fisher model. Under this model, the effective population size equals the census population size (*N*_*e*_ = *N*). The largest population size is consistent with long-term estimates of human effective population size (Li and Durbin, 2011; Gravel *et al*., 2011; Medina-Muñoz *et al*., 2023). We used the two smaller values to examine how progressively stronger genetic drift affects junction dynamics. We did not include mutation or selection.

The ancestral population split into two source populations 900 generations before admixture. These populations then contributed equally to a new admixed population in a single-generation pulse, after which there was no additional migration. Individuals from the source populations were retained in the tree sequence in the generation immediately preceding admixture to serve as references for reconstructing local ancestry. Following admixture, we additionally retained every individual from each generation of the admixed population. This allowed us to reconstruct when junctions formed and how they were transmitted.

We continued each simulation for 2,000 generations after admixture. Assuming a generation time of 25 years, this corresponds to approximately 50,000 years, providing a broad timescale over which to examine post-admixture junction dynamics (Gravel *et al*., 2011; Iasi *et al*., 2021). We designated the final simulated generation as the sampling generation, *G*, and saved the resulting tree sequence for junction extraction and analysis. For each population size, we ran 10 independent replicates with distinct random seeds.

### Ancestry-junction reconstruction and tracking

We reconstructed local ancestry one generation at a time, beginning with the first generation after admixture. Haplotypes from the two source populations were assigned the ancestry states *a*_1_ and *a*_2_. At each generation, we used tree-sequence edges to link each genomic interval to its parental haplotype in the preceding generation and carried that parent’s ancestry state forward. Adjacent intervals with the same state formed ancestry tracts, and changes between states marked ancestry junctions.

Junction births were recorded during local ancestry reconstruction. We treated every junction present in the first generation after admixture as newly formed. In later generations, we identified a new junction when recombination joined segments of different ancestry states at a breakpoint. We assigned each junction a unique identifier and recorded its genomic position, birth generation, and the haplotype on which it first appeared.

We followed each junction across generations. We recorded a transmission event when a descendant inherited the junction position and its adjacent ancestry intervals from the same parental haplotype. For each junction at some position *x*, we counted carrier haplotypes in every generation *g*. These counts defined *Z*_*g*_(*x*), the carrier trajectory from birth until loss or the sampling generation. The full procedure is summarized in Supplementary Algorithm S1.

### Covariance between ancestry junctions

Our theoretical model distinguishes two classes of junction pairs, co-born and cross-generation, each of which can establish positive or negative LD at formation (Figure 1). Here, we focused on pairs with positive initial LD and used the simulated tree sequences to examine how much of their covariance persists across generations.

#### Co-born junction pairs

First, we considered pairs of junctions formed on the same haplotype in the same generation. We identified co-born pairs across all generations of the simulation. Within each birth cohort, we grouped pairs into seven bins based on the distance between their genomic positions: 0–5, 5–10, 10–25, 25–50, 50–100, 100–150, and 150–250 Mb. We randomly sampled up to 2,000 pairs per birth cohort and distance bin. We selected this sample size based on sensitivity analyses showing progressively lower sampling variability as the number of pairs increased. To account for differences in the number of eligible pairs among cohorts and distance bins, we assigned each sampled pair a weight equal to the total number of eligible pairs in its group divided by the number sampled. For example, if a bin contained 10,000 eligible pairs and 2,000 were sampled, each sampled pair received a weight of five. We evaluated covariance at every available generation from pair formation onward and summarized covariance retention at ages 1, 5, 10, 25, 50, and 100 generations. We included only pairs that formed sufficiently early to reach that age by the sampling generation.

The covariance established at formation, *D*_*b*_(*x*_1_, *x*_2_), was given by Equation 10. In each subsequent generation *g*, we counted the number of population haplotypes carrying the first junction, *Z*_*g*_(*x*_1_), the second junction, *Z*_*g*_(*x*_2_), and both junctions, *Z*_*g*_(*x*_1_, *x*_2_). We calculated the covariance between the two junctions as 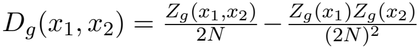. We then calculated the covariance retention within each distance bin as 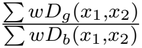, where *w* is the sampling weight assigned to each pair. A value of one indicates that the weighted sum of covariance equals its value at formation, whereas zero indicates that no covariance remains between the junctions.

For each population size, pair age, and distance bin, we used the median of the 10 replicate-level median genomic distances as the representative distance. We averaged covariance retention across replicates and calculated 95% confidence intervals using Student’s *t* distribution.

#### Cross-generation junction pairs

Next, we considered cross-generation pairs in which a younger junction formed on a haplotype already carrying an older junction. We identified cross-generation pairs across all generations of the simulation and grouped them into the same seven distance bins as the co-born analysis. To account for variation in the age of the older junction when the younger junction formed, we further grouped pairs into nine birth-gap bins: 1–5, 6–10, 11–25, 26–50, 51–100, 101–250, 251–500, 501–1,000, and 1,001– 2,000 generations. Within each younger birth cohort, distance, and birth-gap group, we randomly sampled up to 50 junction pairs and weighted them as described in the co-born analysis. We chose this sample size to balance computational cost with the consistency of covariance-retention estimates across independent replicates.

For each pair, we recorded the number of population haplotypes carrying the older junction when the younger junction formed in generation *b*_2_, denoted by 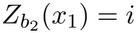. We then used this value to calculate the covariance established at formation, 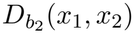, according to Equation 12. We evaluated covariance at every available generation following the birth of the younger junction. We then summarized covariance retention at the same six pair ages as the co-born analysis, measured from the younger junction’s formation. In each generation *g*, we counted the number of population haplotypes carrying the older junction, *Z*_*g*_(*x*_1_), the younger junction, *Z*_*g*_(*x*_2_), and both junctions, *Z*_*g*_(*x*_1_, *x*_2_). We calculated covariance between the two junctions as described for co-born pairs.

Within each distance bin, we calculated covariance retention as 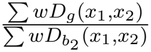, where *w* is the sampling weight assigned to each pair.

We used the same age-dependent eligibility criteria as the co-born analysis and followed the same procedures to calculate representative distances, mean covariance retention, and 95% confidence intervals.

#### Mean covariance

In addition to covariance retention, we examined the magnitude of covariance between junction pairs without normalizing by its initial value. Within each distance bin and pair age, we calculated the weighted mean covariance as 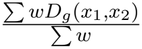for each replicate. We averaged these values across the 10 replicates and calculated 95% confidence intervals using Student’s *t* distribution.

### Junction-count variance

To evaluate how accurately the independence model predicts junction-count variance, we compared its theoretical expectation with the variance observed among simulated haplotypes.

We counted the number of junctions carried by each population haplotype from the first generation of junction formation onward. For each replicate and generation, we calculated the population variance in junction count as the mean squared junction count minus the square of the mean junction count. We averaged these estimates across the 10 replicates and calculated 95% confidence intervals using Student’s *t* distribution.

At each generation, we calculated the corresponding theoretical variance under independence using Equation 8. We used the same population size, chromosome length, recombination rate, and initial ancestry proportion as in the simulations.

To separate the contribution of covariance from discrepancies in the theoretical independence-based variance, we also calculated the marginal variance directly from observed junction frequencies. For each replicate and generation, we calculated the marginal variance of each junction as 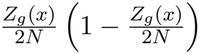. Summing these values across junctions gave the observed marginal variance. We averaged these estimates across replicates and calculated 95% confidence intervals as described above.

### Contribution of net covariance to junction-count variance

To determine how much of the discrepancy between observed and theoretical junction-count variance arises from pairwise covariance, we calculated net covariance, *C*_net,*g*_, as the difference between observed total variance, *V*_obs,*g*_, and observed marginal variance, *V*_marginal,*g*_, within each replicate and generation (Equation 18). For simplicity, we omit the generation index in subsequent simulation comparisons and use *C*_net_, *V*_obs_, and *V*_marginal_ for the corresponding quantities, with *V*_theory_ denoting the theoretical variance under independence, 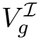. We focused on *N* = 140 and 1, 400, where the independence model showed appreciable departures from observed variance, unlike at *N* = 14, 000 (Figure 3).

We then added the simulation-derived net covariance, *C*_net_, to *V*_theory_ to evaluate how much this adjustment improved agreement with *V*_obs_. For each replicate and generation, we calculated the signed relative error under independence as 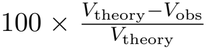 and the covariance-adjusted relative error as 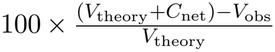. We averaged these estimates across the 10 replicates and calculated 95% confidence intervals using Student’s *t* distribution.

### Assessing the validity of the independence assumption

To investigate when the independence assumption provides a reasonable approximation of junction-count variance, we examined how the relative contribution of net covariance changed across population sizes and generations. We conducted additional forward-time simulations using a 25 Mb chromosome for *N* = 140 and 1, 400. To compare covariance dynamics over equivalent evolutionary timescales, we extended the simulations to five units of scaled time, 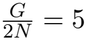, corresponding to 1,400 and 14,000 generations, respectively.

We measured the magnitude of net covariance relative to observed total junction-count variance as 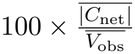. Here, 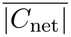 represents the mean absolute net covariance, so that the magnitude is measured regardless of sign, while 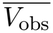 represents the mean observed total variance. We also calculated population-scaled covariance, 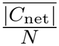, to compare its magnitude across population sizes.

We grouped generations into intervals of 0.05 scaled-time units, 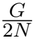, and calculated the mean absolute net covariance and observed total variance within each interval for each replicate. We then averaged the replicate-level estimates across the 10 independent replicates. We calculated 95% confidence intervals using Student’s *t* distribution for absolute and population-scaled covariance and 10,000 paired bootstrap resamples of the replicate-level estimates for relative covariance.

## Results

### Covariance between ancestry junctions

To determine whether associations between ancestry junctions persist across generations, we examined how much of the covariance established at formation remains as junction pairs age. We focused on pairs with positive initial covariance from the two configurations characterized in our theoretical model: co-born and cross-generation pairs. Although mean covariance differed across population sizes (Figure S1), covariance retention, defined as the proportion of initial covariance remaining at a given pair age, followed similar patterns (Figure S2). We therefore focused on *N* = 14, 000 to examine how covariance retention varies with genomic distance and pair age.

For both co-born and cross-generation pairs, covariance retention declined with increasing genomic distance and pair age (Figure 2). At one generation after formation, closely spaced pairs retained nearly all their initial covariance, while pairs separated by 150–250 Mb retained approximately half. As pairs aged, covariance declined more rapidly at greater genomic distances. By 10 generations, pairs separated by more than 50 Mb retained little covariance, whereas pairs within 5 Mb retained approximately 80% of their initial association. Even after 100 generations, these closely spaced pairs retained approximately 20% of their initial covariance. Despite their different formation histories, co-born and cross-generation pairs exhibited nearly identical retention patterns when compared at the same distances and pair ages. This similarity is consistent with Equation 14, which predicts that the subsequent decay of covariance depends on recombination and genetic drift rather than the circumstances of junction formation.

**Figure 2:**
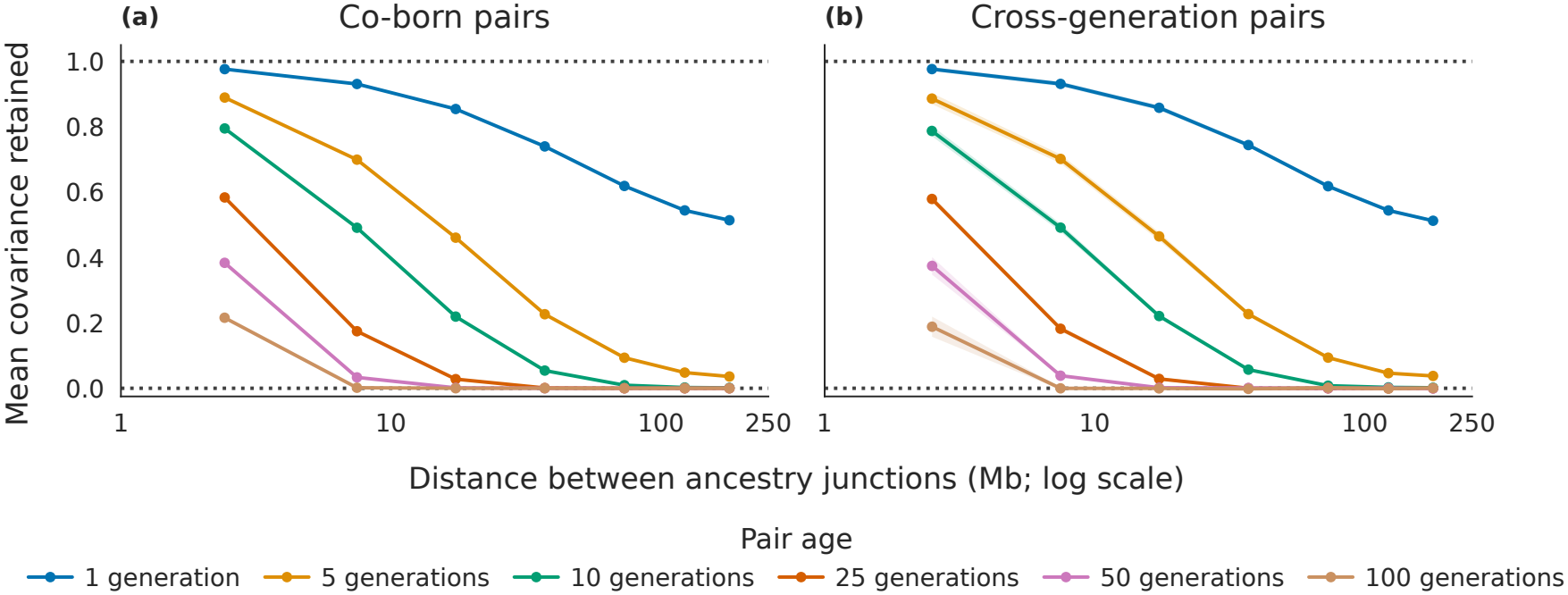
Proportion of initial covariance retained between ancestry junction pairs as a function of genomic distance and pair age. Covariance retained is averaged across ten independent simulation replicates within each distance bin (see Methods). Panels (a) and (b) show junction pairs formed in the same generation (co-born pairs) and in different generations (cross-generation pairs), respectively, for a population size of *N* = 14, 000. Colors indicate pair age, defined as the number of generations elapsed since the formation of both junctions for co-born pairs and since the formation of the younger junction for cross-generation pairs. We plot each estimate at the median of replicate-specific median distances within the corresponding distance bin, with shaded regions indicating 95% confidence intervals. Horizontal dotted lines at one and zero denote complete retention and loss of initial covariance, respectively.

**Figure 3:**
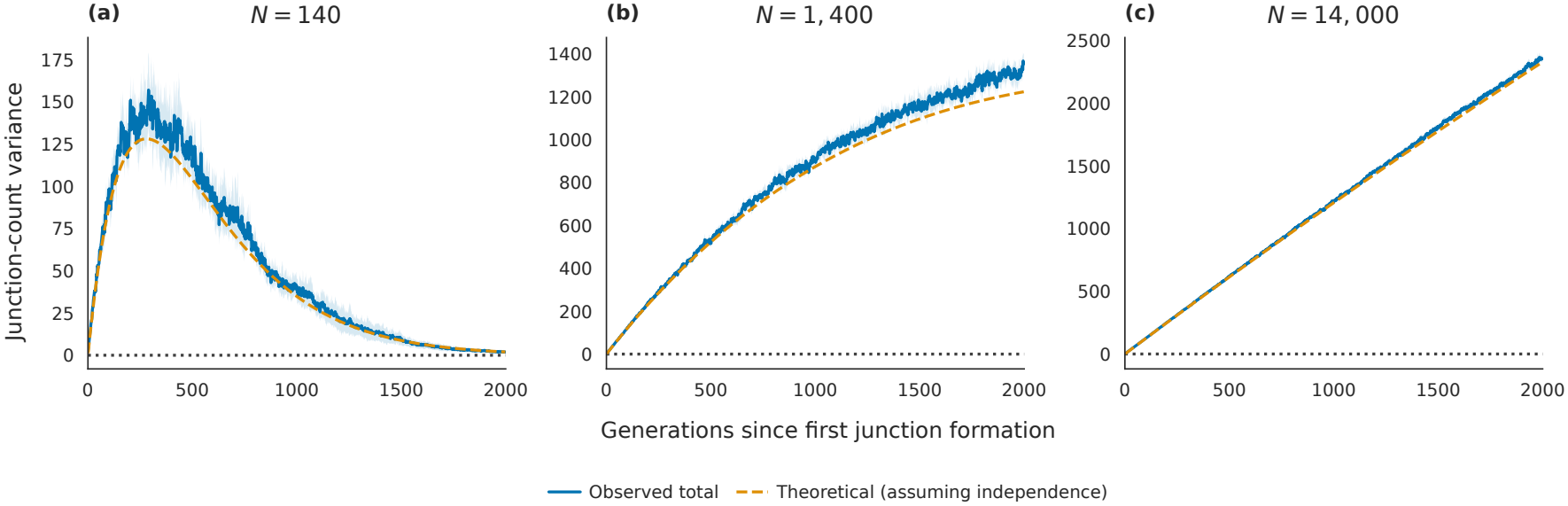
Comparison of observed junction-count variance and theoretical expectations under the assumption of independence. For each generation, we calculated the total variance in junction count among population haplotypes and averaged these values across ten independent simulation replicates (solid blue line). The dashed orange line shows the theoretical expectation given by Equation 8. Panels (a), (b), and (c) correspond to population sizes of *N* = 140, 1, 400, and 14, 000, respectively. Shaded regions indicate 95% confidence intervals around the mean across replicates.

### Junction-count variance

To evaluate how accurately the independence model predicts junction-count variance, we compared the theoretical expectation derived in Equation 8 with the variance observed among simulated haplotypes. We examined this relationship across three population sizes, *N* = 140, 1, 400, and 14, 000.

We found that the agreement between observed junction-count variance and the theoretical expectation under independence varied with population size (Figure 3). At *N* = 140, both observed and theoretical curves increased rapidly, peaked at approximately 300 generations, and then declined toward zero. Despite the similar trajectories, the theoretical model underestimated the observed variance, particularly near the peak. At *N* = 1, 400, variance continued to increase throughout the simulation, although its rate of accumulation slowed over time, with an increased difference between observed and predicted values. In contrast, at *N* = 14, 000, variance increased approximately linearly, and the theoretical expectation resembled the observed variance across all 2,000 generations.

To investigate the source of these discrepancies, we compared the theoretical expectation under independence with the observed marginal variance calculated from individual junction frequencies (Figure S3). Across all three population sizes, the observed marginal variance closely followed the theoretical prediction, even when the observed total variance differed substantially. This agreement suggests that covariance between junctions, rather than deviations in their marginal variances, accounts for most of the discrepancy between observed and predicted junction-count variance.

### Contribution of net covariance to junction-count variance

To characterize how covariance between ancestry junctions contributes to departures from the theoretical expectation under independence, we next compared the observed variance discrepancy (*V*_obs_ − *V*_theory_) with the net covariance between junctions (Figure 4a,b). At *N* = 140, both quantities increased during early generations, peaked at approximately the same time, and subsequently declined toward zero. Their trajectories diverged most during intermediate generations, when net covariance became negative while the observed variance discrepancy remained positive. At *N* = 1, 400, both values increased throughout the simulation and remained closely aligned, with net covariance generally exceeding the observed variance discrepancy.

**Figure 4:**
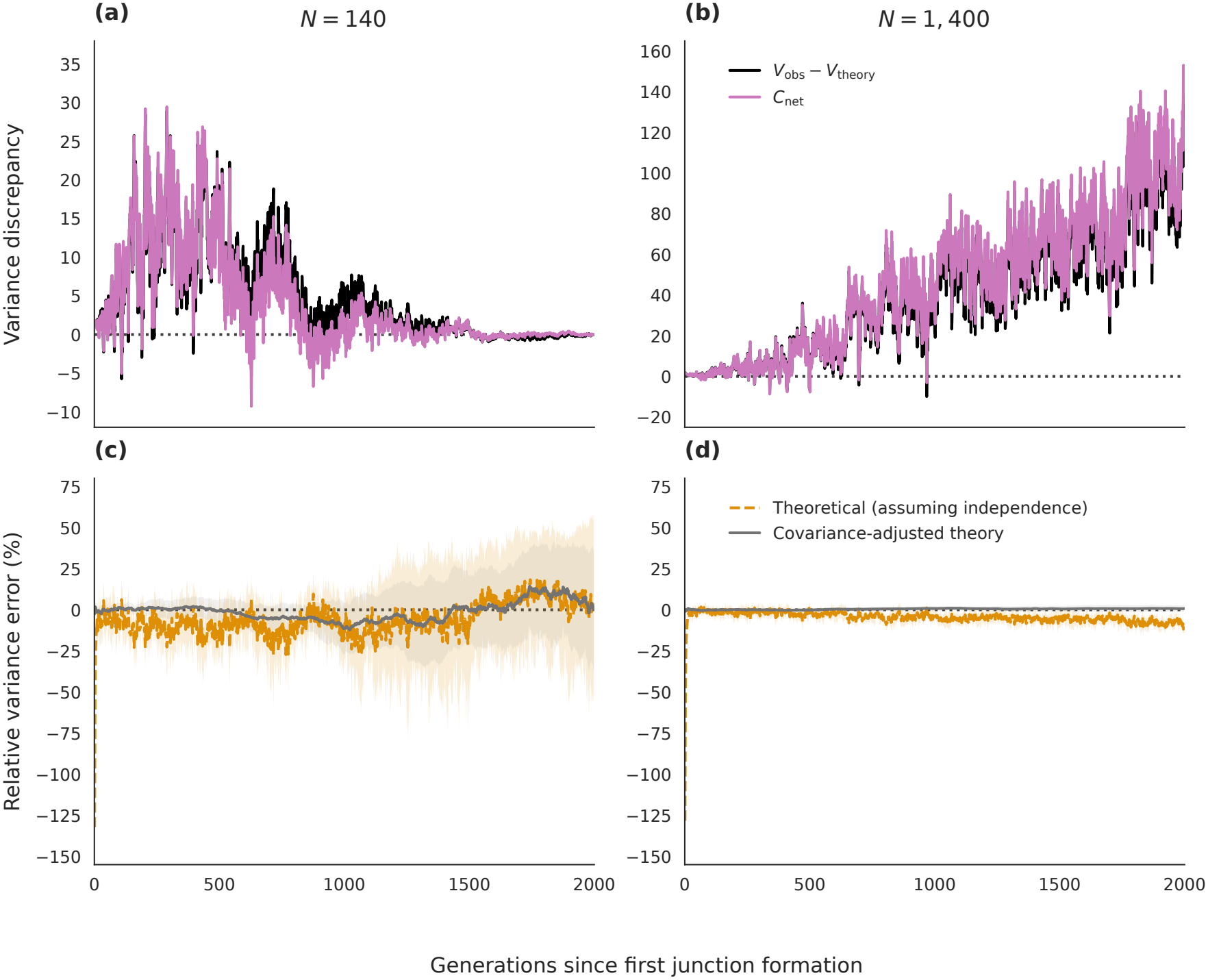
Net covariance accounts for most departures from the theoretical expectation for junction-count variance under independence. Panels (a) and (b) compare observed variance discrepancy (*V*_obs_ − *V*_theory_) with net covariance (*C*_net_) obtained from the simulations. Panels (c) and (d) show the signed relative error under independence, calculated as 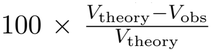, and after incorporating net covariance, calculated as 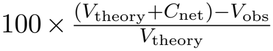. Negative and positive values indicate underestimation and overestimation, respectively. Lines represent means across ten independent simulation replicates, with shaded regions in panels (c) and (d) indicating 95% confidence intervals. The left and right columns correspond to population sizes of *N* = 140 and 1, 400, respectively. Horizontal dotted lines indicate zero discrepancy or error.

During the first 10 generations, the independence model markedly underestimated observed junction-count variance, producing large relative errors in both populations (Figure 4c,d). Although this initial error declined rapidly, the model generally continued to underestimate variance. Incorporating net covariance reduced the magnitude of relative error, bringing the covariance-adjusted predictions closer to the observed values. Agreement was more consistent at *N* = 1, 400, whereas *N* = 140 showed greater fluctuations during intermediate and later generations. Residual errors arose from differences between theoretical and observed marginal variance (Figure S4). Adding net covariance to the observed marginal variance recovered total variance, consistent with the variance decomposition.

### Assessing the validity of the independence assumption

To assess when the independence assumption provides a reasonable approximation of junction-count variance, we compared covariance patterns across population sizes and evolutionary timescales. Relative covariance measures the magnitude of net covariance relative to observed junction-count variance. Lower values therefore indicate a smaller contribution to total variance and a closer approximation under independence. Relative covariance was consistently higher at *N* = 140 than at *N* = 1, 400 across the five scaled-time units tested (Figure 5a). At *N* = 1, 400, relative covariance remained between 10–25%, whereas values at *N* = 140 were typically between 20–40% before increasing sharply after 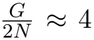 and exceeding 60% by the end of the simulation. Confidence intervals remained relatively narrow at *N* = 1, 400 but widened substantially at later scaled times for *N* = 140, indicating greater variation among replicates (Figure S6a).

**Figure 5:**
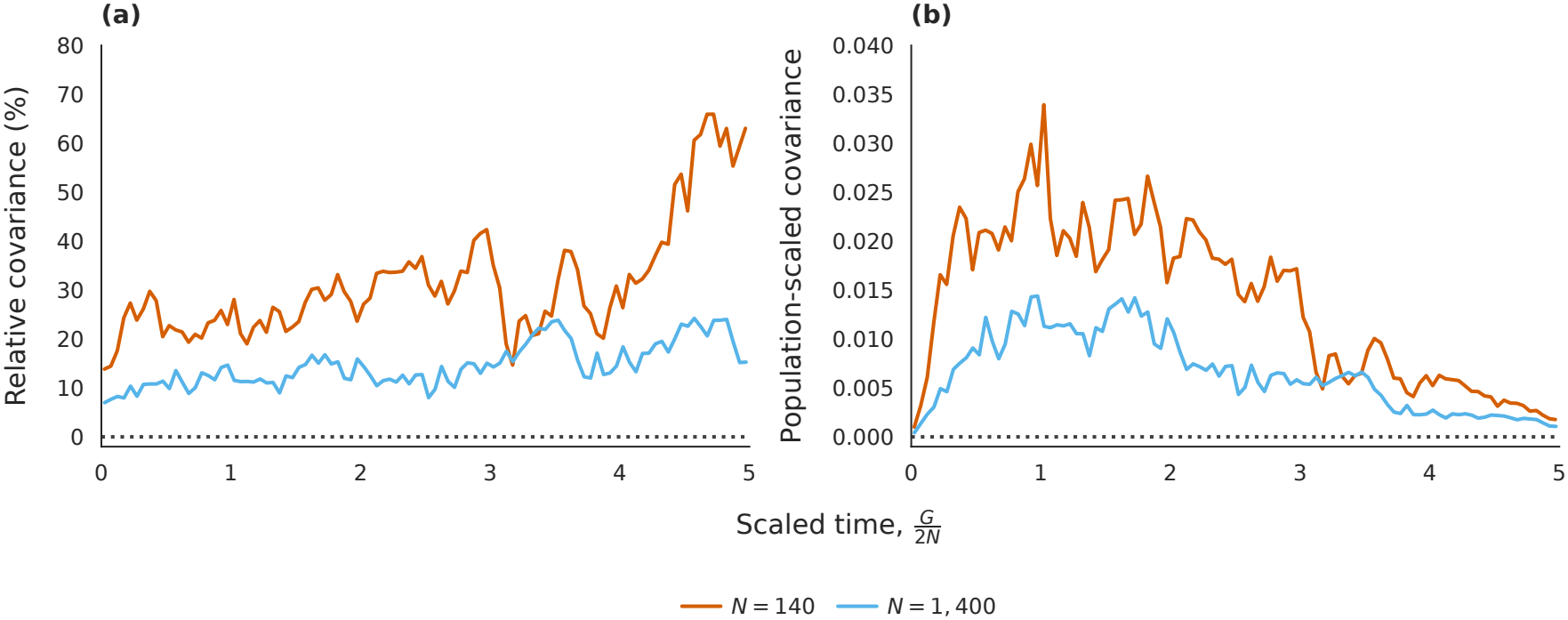
The contribution of net covariance to junction-count variance differs across population sizes and evolutionary timescales. Panel (a) shows relative covariance, calculated as 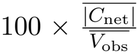, where 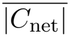 is the mean absolute net covariance and 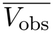 is the mean observed total variance. Panel (b) shows population-scaled covariance, calculated as 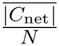. Time is scaled by population size as 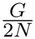, allowing comparison across equivalent evolutionary timescales. Lines represent means across ten independent replicates from the 25 Mb simulations, with orange and blue corresponding to *N* = 140 and *N* = 1, 400, respectively. Horizontal dotted lines indicate zero.

After scaling net covariance by population size, the trajectories for *N* = 140 and *N* = 1, 400 closely aligned (Figure 5b). Population-scaled covariance increased during the first unit of scaled time, reached a maximum near^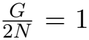^, and subsequently declined toward zero in both populations. Confidence intervals largely overlapped between population sizes and remained relatively narrow across scaled time (Figure S6b).

Before scaling by population size, absolute net covariance was substantially higher at *N* = 1, 400 than at *N* = 140 (Figure S5). This difference is consistent with weaker genetic drift in the larger population, which allows more junctions to remain polymorphic and contribute to covariance over time. Together, these results indicate that the consequences of assuming independence depend on both population size and evolutionary timescale, even when covariance follows similar dynamics after accounting for differences in *N*.

## Discussion

Ancestry junctions are inherited genomic features whose shared histories can generate associations that persist long after they are formed. Here, we show that covariance between junctions decays with genomic distance and pair age, and remains detectable for many generations when junctions are closely linked (Figure 2). Linkage disequilibrium (LD) between junction pairs contributes to variation in junction number among haplotypes. Importantly, we demonstrate that net covariance accounts for much of the discrepancy between observed junction-count variance and predictions that assume independence (Figures 3 and 4). The extent to which covariance between junction pairs alters the total variance depends jointly on population size and evolutionary time (Figure 5). Together, our results establish that independence is not an intrinsic property of ancestry junctions, but an approximation that emerges as the associations among them erode over time.

Ancestry tract-length distributions are widely used to reconstruct admixture history (Pool and Nielsen, 2009; Gravel *et al*., 2011), yet individual tract lengths need not be independently distributed. Correlations among tract lengths can persist under Wright–Fisher dynamics and bias inference about the timing and number of admixture events when independence is assumed (Liang and Nielsen, 2014). Departures from independence were particularly pronounced in the generations immediately following admixture, when the independence model substantially underestimated junction-count variance. Our results extend this observation to the junctions delimiting ancestry tracts and provide a framework for evaluating when dependence among junctions should be incorporated into ancestry-based inference.

The persistence and decay of covariance between ancestry junctions reflect a broader population genetic principle whereby recombination progressively erodes associations among linked genomic regions (Hill and Robertson, 1968; Ohta and Kimura, 1969). LD is shaped by drift, recombination, selection, and demography, and its dynamics have been extensively characterized theoretically (VanLiere and Rosenberg, 2008; Kang and Rosenberg, 2020). These dynamics have also provided a rich source of information about past populations (Slatkin, 2008; Sved and Hill, 2018). For example, patterns of LD decay across the chromosome have been used to reconstruct population history (Li and Stephens, 2003; Li and Durbin, 2011; Terhorst *et al*., 2017; Santiago *et al*., 2025), estimate the timing of admixture and introgression (Sankararaman *et al*., 2012; Loh *et al*., 2013; Ragsdale and Gravel, 2019), and date founder events (Tournebize *et al*., 2022). Thus, the covariance among ancestry junctions may contain information about admixture history that cannot be recovered from junction counts or other summaries that treat junctions independently. Junction covariance could therefore complement tract-length distributions as an additional signal for testing and refining demographic models.

Advances in local ancestry inference increasingly make this structure accessible in empirical genomes. Methods such as RFMix (Maples *et al*., 2013) and FLARE (Browning *et al*., 2023) assign ancestry along admixed chromosomes, allowing junctions to be identified at the boundaries between ancestry tracts. The resulting ancestry tracts can then be analyzed by methods such as TRACTS (Gravel, 2012) and MultiWaver 2.0 (Ni *et al*., 2019) to reconstruct admixture histories. Incorporating covariance among junctions could extend these analyses beyond summaries of individual tracts or junctions. Applying this framework to empirical data will first require determining how uncertainty in local ancestry assignment affects both junction detection and the covariance measured among junctions.

The dependence observed here emerges under deliberately simple conditions, with uniform recombination and no selection or subsequent gene flow. Real recombination landscapes introduce additional structure that could alter both the formation and persistence of junction associations. Recombination rates vary substantially along chromosomes, with hotspots and coldspots concentrating crossovers in some regions while suppressing them in others (Nachman, 2002; Haenel *et al*., 2018), and crossover interference further alters the spacing of nearby crossovers (McPeek and Speed, 1995; Stapley *et al*., 2017; Berchowitz and Copenhaver, 2010). These features could cause spatial heterogeneity in both the density of ancestry junctions and the strength of covariance among them relative to expectations under uniform recombination (Li and Stephens, 2003). Selection could introduce additional dependence between junctions by altering the frequencies of the haplotypes on which they occur. Continued gene flow could likewise generate junctions at different times, altering the formation and decay of covariance among them. Extending our framework to heterogeneous recombination, selection, and recurrent gene flow will therefore be important for understanding how junction covariance is expressed in empirical genomes.

Our finding that junction covariance depends on population size, together with previous work showing that junction counts are informative about hybridization history (Hvala *et al*., 2018; Frayer and Payseur, 2021; Janzen and Miró Pina, 2022), suggests that our model may be particularly informative for understanding the genomic consequences of managed gene flow in conservation genomics. This is because many populations threatened by extinction experience strong genetic drift due to shrinking numbers (Kyriazis *et al*., 2021, 2025) and prolonged isolation (Kardos *et al*., 2018; Robinson *et al*., 2018, 2019; Mooney *et al*., 2023; Armstrong *et al*., 2024; Niehaus *et al*., 2026). Managed gene flow can restore genetic variation by introducing individuals from genetically differentiated populations (Frankham, 2015). Genetic rescue efforts in Isle Royale wolves (Adams *et al*., 2011; Hedrick *et al*., 2019), mountain pygmy possums (Weeks *et al*., 2017), Pacific pocket mice (Wilder *et al*., 2020), Florida panthers (Onorato *et al*., 2024; Aguilar-Gómez *et al*., 2025), and scrub-jays (Linderoth *et al*., 2025) have generated admixed populations in which introduced ancestry can be followed across generations.

These systems bring together two forces central to our results. Recent admixture generates new ancestry junctions, while strong drift shapes the persistence and distribution of the resulting associations among them. Tracking junction dynamics alongside ancestry proportions and tract lengths could reveal how introduced ancestry is fragmented, retained, and redistributed following managed gene flow. These patterns could also help distinguish the breakdown of introduced ancestry through recombination from changes driven by drift or selection. By generating expectations under different population sizes, admixture strategies, and demographic histories, our framework could ultimately help evaluate the persistence of introduced ancestry and inform assessments of the long-term outcomes of genetic rescue.

### Conclusion

Ancestry junctions record the history of admixed genomes not only through their abundance and genomic positions, but also through the relationships that develop among them. By following these relationships from their formation through subsequent generations, we show how recombination and genetic drift shape their persistence and their contribution to variation among haplotypes. Our variance decomposition further shows that junction-count variance cannot always be understood from the marginal behavior of individual junctions alone. Accounting for dependence between junction pairs provides a clearer basis for determining when independence is an adequate approximation and when covariance represents a meaningful component of ancestry structure. More broadly, the relationships among ancestry junctions offer an additional dimension through which the evolutionary history of admixed populations can be understood.

## Acknowledgments

The authors would like to thank members of the Edge lab for helpful discussions of this work throughout the process. SN and JAM were supported by NIH grant R35GM159982. JAM was also supported by the WiSE Gabilan Assistant Professorship at USC.

The authors used ChatGPT (OpenAI, GPT-5.6) for coding assistance, debugging, and review of derivations. It was also used for improving clarity of text. We verified all AI-assisted contributions and take full responsibility for scientific content and conclusions.

## Web Resources

Code and processed data required to reproduce the analyses and figures are available at: https://github.com/ShirNat/Ancestry_junction_covariance_in_admixed_genomes

## Declaration of interests

The authors declare no competing interests.

## Notes

### Competing Interest Statement

The authors have declared no competing interest.

### Summary of Updates

We have added new citations that were missed in the previous version as well as an AI disclosure statement.

## References

Adams, J. R., L. M. Vucetich, P. W. Hedrick, R. O. Peterson, and J. A. Vucetich, 2011 Genomic sweep and potential genetic rescue during limiting environmental conditions in an isolated wolf population. Proceedings of the Royal Society B: Biological Sciences 278: 3336.

Aguilar-Gómez, D., L. Yuan, Y. Zhang, A. Ochoa, M. Culver, R. R. Fitak, D. Onorato, K. E. Lohmueller, and R. Nielsen, 2025 Genetic rescue of Florida panthers reduced homozygosity but did not swamp ancestral genotypes. Proceedings of the National Academy of Sciences 122: e2410945122.

Armstrong, E. E., J. A. Mooney, K. A. Solari, B. Y. Kim, G. S. Barsh, V. B. Grant, G. Greenbaum, C. B. Kaelin, K. Panchenko, J. K. Pickrell, et al., 2024 Unraveling the genomic diversity and admixture history of captive tigers in the united states. Proceedings of the National Academy of Sciences 121: e2402924121.

Baharian, S., M. Barakatt, C. R. Gignoux, S. Shringarpure, J. Errington, W. J. Blot, C. D. Bustamante, E. E. Kenny, S. M. Williams, M. C. Aldrich, et al., 2016 The great migration and African-American genomic diversity. PLOS Genetics 12: e1006059.

Bennett, J. H., 1953 Junctions in inbreeding. Genetica 26: 392–406.

Bennett, J. H., 1954 The distribution of heterogeneity upon inbreeding. Journal of the Royal Statistical Society. Series B (Methodological) 16: 88–99.

Berchowitz, L. E. and G. P. Copenhaver, 2010 Genetic interference: don’t stand so close to me. Current genomics 11: 91–102.

Browning, S. R., R. K. Waples, and B. L. Browning, 2023 Fast, accurate local ancestry inference with FLARE. The American Journal of Human Genetics 110: 326–335.

Chapman, N. H. and E. A. Thompson, 2002 The effect of population history on the lengths of ancestral chromosome segments. Genetics 162: 449–458.

Dai, C. L., M. M. Vazifeh, C.-H. Yeang, R. Tachet, R. S. Wells, M. G. Vilar, M. J. Daly, C. Ratti, and A. R. Martin, 2020 Population histories of the united states revealed through fine-scale migration and haplotype analysis. The American Journal of Human Genetics 106: 371–388.

Fisher, R. A., 1930 The genetical theory of natural selection. Clarendon Press, Oxford.

Fisher, R. A., 1949 The Theory of Inbreeding. Second edition.

Fisher, R. A., 1954 A fuller theory of “junctions” in inbreeding. Heredity 8: 187–197.

Frankham, R., 2015 Genetic rescue of small inbred populations: meta-analysis reveals large and consistent benefits of gene flow. Molecular Ecology 24: 2610–2618.

Frayer, M. E. and B. A. Payseur, 2021 Demographic history shapes genomic ancestry in hybrid zones. Ecology and Evolution 11: 10290–10302.

Gillespie, J. H., 2004 Population genetics: a concise guide. Johns Hopkins University Press, Baltimore, Md, second edition.

Gopalan, S., S. P. Smith, K. Korunes, I. Hamid, S. Ramachandran, and A. Goldberg, 2022 Human genetic admixture through the lens of population genomics. Philosophical Transactions of the Royal Society B 377: 20200410.

Gravel, S., 2012 Population genetics models of local ancestry. Genetics 191: 607–619.

Gravel, S., B. M. Henn, R. N. Gutenkunst, A. R. Indap, G. T. Marth, A. G. Clark, F. Yu, R. A. Gibbs, The 1000 Genomes Project, C. D. Bustamante, et al., 2011 Demographic history and rare allele sharing among human populations. Proceedings of the National Academy of Sciences 108: 11983–11988.

Gravel, S., F. Zakharia, A. Moreno-Estrada, J. K. Byrnes, M. Muzzio, J. L. Rodriguez-Flores, E. E. Kenny, C. R. Gignoux, B. K. Maples, W. Guiblet, et al., 2013 Reconstructing Native American Migrations from Whole-Genome and Whole-Exome Data. PloS Genetics 9: e1004023.

Haenel, Q., T. G. Laurentino, M. Roesti, and D. Berner, 2018 Meta-analysis of chromosome-scale crossover rate variation in eukaryotes and its significance to evolutionary genomics. Molecular ecology 27: 2477–2497.

Haldane, J. B. S., 1919 The combination of linkage values, and the calculation of distances between the loci of linked factors. Journal of Genetics 8.

Haller, B. C., J. Galloway, J. Kelleher, P. W. Messer, and P. L. Ralph, 2019 Tree-sequence recording in SLiM opens new horizons for forward-time simulation of whole genomes. Molecular Ecology Resources 19: 552–566.

Haller, B. C., P. L. Ralph, and P. W. Messer, 2026 SLiM 5: Eco-evolutionary Simulations Across Multiple Chromosomes and Full Genomes. Molecular Biology and Evolution 43: msaf313.

Hartl, D. L. and A. G. Clark, 2007 Principles of Population Genetics. Sinauer associates, Sunderland, Mass, fourth edition.

Hedrick, P., J. Robinson, R. O. Peterson, and J. A. Vucetich, 2019 Genetics and extinction and the example of isle royale wolves. Animal Conservation 22: 302–309.

Hill, W. and A. Robertson, 1968 Linkage disequilibrium in finite populations. Theoretical and applied genetics 38: 226–231.

Hvala, J. A., M. E. Frayer, and B. A. Payseur, 2018 Signatures of hybridization and speciation in genomic patterns of ancestry. Evolution 72: 1540–1552.

Iasi, L. N. M., H. Ringbauer, and B. M. Peter, 2021 An Extended Admixture Pulse Model Reveals the Limitations to Human–Neandertal Introgression Dating. Molecular Biology and Evolution 38: 5156–5174.

Janzen, T. and V. Miró Pina, 2022 Estimating the time since admixture from phased and unphased molecular data. Molecular Ecology Resources 22: 908–926.

Janzen, T., A. W. Nolte, and A. Traulsen, 2018 The breakdown of genomic ancestry blocks in hybrid lineages given a finite number of recombination sites: breakdown of ancestry blocks after hybridization. Evolution 72: 735–750.

Kang, J. T. and N. A. Rosenberg, 2020 Mathematical properties of linkage disequilibrium statistics defined by normalization of the coefficient d= p ab–p a p b. Human Heredity 84: 127–143.

Kardos, M., M. Åkesson, T. Fountain, Ø. Flagstad, O. Liberg, P. Olason, H. Sand, P. Wabakken, C. Wikenros, and H. Ellegren, 2018 Genomic consequences of intensive inbreeding in an isolated wolf population. Nature ecology & evolution 2: 124–131.

Kyriazis, C. C., J. A. Robinson, and K. E. Lohmueller, 2025 Long runs of homozygosity are reliable genomic markers of inbreeding depression. Trends in Ecology & Evolution .

Kyriazis, C. C., R. K. Wayne, and K. E. Lohmueller, 2021 Strongly deleterious mutations are a primary determinant of extinction risk due to inbreeding depression. Evolution letters 5: 33–47.

Lewontin, R. C., 1972 The Apportionment of Human Diversity. In Evolutionary Biology, edited by T. Dobzhansky, M. K. Hecht, and W. C. Steere, pp. 381–398, Springer US, New York, NY.

Lewontin, R. C. and K. Kojima, 1960 The evolutionary dynamics of complex polymorphisms,,. Evolution 14: 458–472.

Li, H. and R. Durbin, 2011 Inference of human population history from individual whole-genome sequences. Nature 475: 493–496.

Li, N. and M. Stephens, 2003 Modeling linkage disequilibrium and identifying recombination hotspots using single-nucleotide polymorphism data. Genetics 165: 2213–2233.

Liang, M. and R. Nielsen, 2014 The lengths of admixture tracts. Genetics 197: 953–967.

Linderoth, T., L. Deaner, N. Chen, R. Bowman, R. K. Boughton, and S. W. Fitzpatrick, 2025 Translocations spur population growth but fail to prevent genetic erosion in imperiled florida scrub-jays. Current Biology 35: 1391–1399.

Loh, P.-R., M. Lipson, N. Patterson, P. Moorjani, J. K. Pickrell, D. Reich, and B. Berger, 2013 Inferring admixture histories of human populations using linkage disequilibrium. Genetics 193: 1233–1254.

Maples, B. K., S. Gravel, E. E. Kenny, and C. D. Bustamante, 2013 RFMix: a discriminative modeling approach for rapid and robust local-ancestry inference. American Journal of Human Genetics 93: 278–288.

McPeek, M. S. and T. P. Speed, 1995 Modeling interference in genetic recombination. Genetics 139: 1031–1044.

Medina-Muñoz, S. G., D. Ortega-Del Vecchyo, L. P. Cruz-Hervert, L. Ferreyra-Reyes, L. García-García, A. Moreno-Estrada, and A. P. Ragsdale, 2023 Demographic modeling of admixed Latin American populations from whole genomes. The American Journal of Human Genetics 110: 1804–1816.

Mooney, J. A., L. Agranat-Tamir, J. K. Pritchard, and N. A. Rosenberg, 2023 On the number of genealogical ancestors tracing to the source groups of an admixed population. GENETICS 224: iyad079.

Mooney, J. A., C. D. Huber, J. H. Sul, C. D. Marsden, Z. Zhang, C. Sabatti, A. Ruiz-Linares, G. Bedoya, S. C. Fears, B. Kremeyer, et al., 2018 Understanding the hidden complexity of latin american population isolates. The American Journal of Human Genetics 103: 707–726.

Mooney, J. A., C. D. Marsden, A. Yohannes, R. K. Wayne, and K. E. Lohmueller, 2023 Long-term small population size, deleterious variation, and altitude adaptation in the ethiopian wolf, a severely endangered canid. Molecular Biology and Evolution 40: msac277.

Moorjani, P., N. Patterson, J. N. Hirschhorn, A. Keinan, L. Hao, G. Atzmon, E. Burns, H. Ostrer, A. L. Price, and D. Reich, 2011 The history of African gene flow into Southern Europeans, Levantines, and Jews. PLoS genetics 7: e1001373.

Moreno-Estrada, A., S. Gravel, F. Zakharia, J. L. McCauley, J. K. Byrnes, C. R. Gignoux, P. A. Ortiz-Tello, R. J. Martínez, D. J. Hedges, R. W. Morris, et al., 2013 Reconstructing the population genetic history of the caribbean. PLoS genetics 9: e1003925.

Nachman, M. W., 2002 Variation in recombination rate across the genome: evidence and implications. Current opinion in genetics & development 12: 657–663.

Nataneli, S., A. L. Karatas, T. Ferrari, R. A. Patel, and J. A. Mooney, 2026 Analytical expectations for ancestry junction accumulation in admixed genomes. GENETICS p. iyag062.

Ni, X., K. Yuan, C. Liu, Q. Feng, L. Tian, Z. Ma, and S. Xu, 2019 MultiWaver 2.0: modeling discrete and continuous gene flow to reconstruct complex population admixtures. European Journal of Human Genetics 27: 133–139.

Niehaus, J., M. Imlau, S. Keller, I. Marti, C. Breitenmoser, A. Letko, V. Jagannathan, L. A. Hiller, A. Naguleswaran, S. Rottenberg, et al., 2026 Lynx reintroduction from a bottlenecked source exposes a lethal genetic defect. Nature Ecology & Evolution pp. 1–10.

Ohta, T. and M. Kimura, 1969 Linkage disequilibrium at steady state determined by random genetic drift and recurrent mutation. Genetics 63: 229.

Onorato, D. P., M. W. Cunningham, M. Lotz, M. Criffield, D. Shindle, A. Johnson, B. C. F. Clemons, C. P. Shea, M. E. Roelke-Parker, W. E. Johnson, et al., 2024 Multi-generational benefits of genetic rescue. Scientific Reports 14: 17519.

Pool, J. E. and R. Nielsen, 2009 Inference of historical changes in migration rate from the lengths of migrant tracts. Genetics 181: 711–719.

Ragsdale, A. P. and S. Gravel, 2019 Models of archaic admixture and recent history from two-locus statistics. PLoS genetics 15: e1008204.

Robinson, J. A., C. Brown, B. Y. Kim, K. E. Lohmueller, and R. K. Wayne, 2018 Purging of strongly deleterious mutations explains long-term persistence and absence of inbreeding depression in island foxes. Current Biology 28: 3487–3494.e4.

Robinson, J. A., J. Räikkönen, L. M. Vucetich, J. A. Vucetich, R. O. Peterson, K. E. Lohmueller, and R. K. Wayne, 2019 Genomic signatures of extensive inbreeding in isle royale wolves, a population on the threshold of extinction. Science Advances 5: eaau0757.

Sankararaman, S., N. Patterson, H. Li, S. Pääbo, and D. Reich, 2012 The date of inter-breeding between neandertals and modern humans. PLoS Genetics 8: e1002947.

Santiago, E., C. Köpke, and A. Caballero, 2025 Accounting for population structure and data quality in demographic inference with linkage disequilibrium methods. Nature Communications 16: 6054.

Slatkin, M., 2008 Linkage disequilibrium—understanding the evolutionary past and mapping the medical future. Nature Reviews Genetics 9: 477–485.

Stam, P., 1980 The distribution of the fraction of the genome identical by descent in finite random mating populations. Genetical Research 35: 131–155.

Stapley, J., P. G. D. Feulner, S. E. Johnston, A. W. Santure, and C. M. Smadja, 2017 Variation in recombination frequency and distribution across eukaryotes: patterns and processes. Philosophical Transactions of the Royal Society B: Biological Sciences 372: 20160455.

Sved, J. A. and W. G. Hill, 2018 One hundred years of linkage disequilibrium. Genetics 209: 629–636.

Terhorst, J., J. A. Kamm, and Y. S. Song, 2017 Robust and scalable inference of population history from hundreds of unphased whole genomes. Nature genetics 49: 303–309.

Tournebize, R., G. Chu, and P. Moorjani, 2022 Reconstructing the history of founder events using genome-wide patterns of allele sharing across individuals. PLOS Genetics 18: e1010243.

VanLiere, J. M. and N. A. Rosenberg, 2008 Mathematical properties of the r2 measure of linkage disequilibrium. Theoretical population biology 74: 130–137.

Weeks, A. R., D. Heinze, L. Perrin, J. Stoklosa, A. A. Hoffmann, A. Van Rooyen, T. Kelly, and I. Mansergh, 2017 Genetic rescue increases fitness and aids rapid recovery of an endangered marsupial population. Nature Communications 8: 1071.

Wilder, A. P., A. Y. Navarro, S. N. King, W. B. Miller, S. M. Thomas, C. C. Steiner, O. A. Ryder, and D. M. Shier, 2020 Fitness costs associated with ancestry to isolated populations of an endangered species. Conservation Genetics 21: 589–601.

Wright, S., 1931 Evolution in Mendelian populations. Genetics 16: 97–159.

