## Supplement for "The emergence of independence among ancestry junctions in admixed genomes"

### Supplementary Material

#### S1 Supplemental Theory

Table S1: Notation used in the theoretical framework.

| Symbol | Description |
| --- | --- |
| $\lvert L \rvert$ | Length of the genomic segment under consideration [a] |
| $x$ | Genomic position of the focal ancestry junction [b] |
| $b$ | Birth generation of the focal ancestry junction [c] |
| $g$ | Forward-time generation index [c] |
| $G$ | Sampling generation [c] |
| $N_e$ | Effective size of the admixed population |
| $r_{a_1}$, $r_{a_2}$ | Recombination rates associated with ancestries $a_1$ and $a_2$ [d] |
| $p_{a_1,0}$ | Initial proportion of ancestry $a_1$ at admixture |
| $Z_g(x)$ | Number of population haplotypes carrying the focal junction at position $x$ in generation $g$, where $Z_g(x) \in \{0, 1, \ldots, 2N_e\}$ |
| $S_g$ | Number of new ancestry junctions formed on a single haplotype in generation $g$ [e] |
| $J_G$ | Total number of ancestry junctions carried by a haplotype sampled in generation $G$ [e] |
| $Y_g(x)$ | Indicator of whether a sampled haplotype carries the focal junction at position $x$ |
| $c(x_1, x_2)$ | Recombination fraction between junction positions $x_1$ and $x_2$ |
| $D_g(x_1, x_2)$ | Linkage disequilibrium between the focal junctions at positions $x_1$ and $x_2$ in generation $g$ |

[a] The segment length $|L|$ may be measured in base pairs, number of loci, or map units.

[b] For a junction pair, $x_1$ and $x_2$ denote the positions of the two focal junctions.

[c] Generations are indexed forward from admixture, with $g = 0$ immediately after admixture and $g = G$ at sampling. A junction born in generation $b$ has $b \in \{0, 1, \ldots, G-1\}$. For a cross-generation pair, $b_1$ and $b_2$ denote the birth generations of the older and younger junctions, respectively, with $b_1 < b_2$.

[d] The rates $r_{a_1}$ and $r_{a_2}$ describe recombination associated with each ancestry and determine junction formation. They are distinct from the recombination fraction $c(x_1, x_2)$ used to describe transmission between two junction positions.

[e] Dependence on the focal segment $L$ is omitted because the segment remains fixed throughout the analysis.

#### S1.1 Derivation of the expected junction-carrier count across generations

As established in the main text, the expected junction-carrier count in generation $g$, conditional on $Z_{g-1}(x) = i$, is

$$\mathbb{E}\left[Z_g(x) \mid Z_{g-1}(x) = i\right] = i.$$

To extend this result across generations, we condition on the possible values of $Z_{g-1}(x)$ and apply the law of total expectation:

$$\begin{aligned}
\mathbb{E}\left[Z_g(x) \mid Z_b(x) = 1\right] &= \sum_{i=0}^{2N_e} \mathbb{E}\left[Z_g(x) \mid Z_{g-1}(x) = i\right] \mathbb{P}\left(Z_{g-1}(x) = i \mid Z_b(x) = 1\right) \\
&= \sum_{i=0}^{2N_e} i \, \mathbb{P}\left(Z_{g-1}(x) = i \mid Z_b(x) = 1\right) \\
&= \mathbb{E}\left[Z_{g-1}(x) \mid Z_b(x) = 1\right].
\end{aligned}$$

Thus, the expected junction-carrier count is unchanged between successive generations. Iterating this recursion from the initial condition $Z_b(x) = 1$ gives

$$\mathbb{E}\left[Z_g(x) \mid Z_b(x) = 1\right] = 1, \qquad g = b, \ldots, G.$$

In particular, at the sampling generation,

$$\mathbb{E}\left[Z_G(x) \mid Z_b(x) = 1\right] = 1.$$

Although the realized junction-carrier count changes through stochastic transmission, its expectation remains equal to the single carrier present at formation.

#### S1.2 Derivation of the variance in junction-carrier count across generations

To derive the variance in junction-carrier count across generations, we apply the law of total variance conditional on the initial state $Z_b(x) = 1$:

$$\begin{aligned}
\mathrm{Var}[Z_g(x) \mid Z_b(x) = 1] &= \mathbb{E}[\mathrm{Var}(Z_g(x) \mid Z_{g-1}(x)) | Z_b(x) = 1] \\
&\quad + \mathrm{Var}[\mathbb{E}(Z_g(x) \mid Z_{g-1}(x)) | Z_b(x) = 1].
\end{aligned}$$

Conditional on $Z_{g-1}(x)$, the binomial transition gives

$$\mathbb{E}[Z_g(x) \mid Z_{g-1}(x)] = Z_{g-1}(x)$$

and

$$\mathrm{Var}[Z_g(x) \mid Z_{g-1}(x)] = Z_{g-1}(x) \left(1 - \frac{Z_{g-1}(x)}{2N_e}\right).$$

Substituting these expressions into the law of total variance gives

$$\begin{aligned}
\mathrm{Var}[Z_g(x) \mid Z_b(x) = 1] = {} & \mathbb{E}\left[ Z_{g-1}(x) \left(1 - \frac{Z_{g-1}(x)}{2N_e}\right) \middle| Z_b(x) = 1 \right] \\
& + \mathrm{Var}[Z_{g-1}(x) \mid Z_b(x) = 1].
\end{aligned}$$

Expanding the expectation yields

$$\begin{aligned}
\mathrm{Var}[Z_g(x) \mid Z_b(x) = 1] = {} & \mathbb{E}[Z_{g-1}(x) \mid Z_b(x) = 1] \\
& - \frac{1}{2N_e} \mathbb{E}\big[Z_{g-1}(x)^2 \mid Z_b(x) = 1\big] \\
& + \mathrm{Var}[Z_{g-1}(x) \mid Z_b(x) = 1].
\end{aligned}$$

As shown in Supplementary Section S1.1,

$$\mathbb{E}[Z_{g-1}(x) \mid Z_b(x) = 1] = 1.$$

The corresponding second moment is

$$\begin{aligned}
\mathbb{E}\big[Z_{g-1}(x)^2 \mid Z_b(x) = 1\big] &= \mathrm{Var}[Z_{g-1}(x) \mid Z_b(x) = 1] + (\mathbb{E}[Z_{g-1}(x) \mid Z_b(x) = 1])^2 \\
&= \mathrm{Var}[Z_{g-1}(x) \mid Z_b(x) = 1] + 1.
\end{aligned}$$

Substituting these results gives the recurrence

$$\mathrm{Var}[Z_g(x) \mid Z_b(x) = 1] = \left(1 - \frac{1}{2N_e}\right) (\mathrm{Var}[Z_{g-1}(x) \mid Z_b(x) = 1] + 1).$$

To solve the recurrence, define

$$V_g = \mathrm{Var}[Z_g(x) \mid Z_b(x) = 1], \qquad q = 1 - \frac{1}{2N_e}.$$

At birth, $Z_b(x) = 1$ deterministically, so $V_b = 0$. The recurrence becomes

$$V_g = q(V_{g-1} + 1).$$

Repeated substitution gives

$$\begin{aligned} V_g &= q + q^2 + \cdots + q^{g-b} \\ &= \sum_{k=1}^{g-b} q^k \\ &= q \frac{1 - q^{g-b}}{1 - q}. \end{aligned}$$

Substituting $q = 1 - 1/(2N_e)$ yields

$$V_g = (2N_e - 1) \left[ 1 - \left( 1 - \frac{1}{2N_e} \right)^{g-b} \right].$$

Restoring the definition of $V_g$,

$$\mathrm{Var}[Z_g(x) \mid Z_b(x) = 1] = (2N_e - 1) \left[ 1 - \left( 1 - \frac{1}{2N_e} \right)^{g-b} \right].$$

Setting $g = G$ gives the sampling variance reported in the main text,

$$\mathrm{Var}[Z_G(x) \mid Z_b(x) = 1] = (2N_e - 1) \left[ 1 - \left( 1 - \frac{1}{2N_e} \right)^{G-b} \right].$$

#### S1.3 Probabilities of loss, persistence, and fixation

The distribution of the junction-carrier count determines whether a focal junction is lost or persists, with persistence encompassing both polymorphic and fixed junctions. Conditional on $Z_{g-1}(x) = i$, loss occurs when none of the $2N_e$ descendant haplotypes inherits the junction, whereas fixation occurs when all descendant haplotypes inherit it. The corresponding one-generation probabilities are

$$
\begin{aligned}
\mathbb{P}\left(Z_g(x) = 0 \mid Z_{g-1}(x) = i\right) &= \left(1 - \frac{i}{2N_e}\right)^{2N_e}, \\
\mathbb{P}\left(Z_g(x) > 0 \mid Z_{g-1}(x) = i\right) &= 1 - \left(1 - \frac{i}{2N_e}\right)^{2N_e}, \\
\mathbb{P}\left(Z_g(x) = 2N_e \mid Z_{g-1}(x) = i\right) &= \left(\frac{i}{2N_e}\right)^{2N_e}, \\
\mathbb{P}\left(0 < Z_g(x) < 2N_e \mid Z_{g-1}(x) = i\right) &= 1 - \left(1 - \frac{i}{2N_e}\right)^{2N_e} - \left(\frac{i}{2N_e}\right)^{2N_e}.
\end{aligned}
$$

At the sampling generation, these probabilities depend on the distribution of $Z_G(x)$:

$$
\begin{aligned}
\text{Loss:} \quad & \mathbb{P}\left(Z_G(x) = 0 \mid Z_b(x) = 1\right), \\
\text{Persistence:} \quad & \mathbb{P}\left(Z_G(x) > 0 \mid Z_b(x) = 1\right) = 1 - \mathbb{P}\left(Z_G(x) = 0 \mid Z_b(x) = 1\right), \\
\text{Fixation:} \quad & \mathbb{P}\left(Z_G(x) = 2N_e \mid Z_b(x) = 1\right), \\
\text{Polymorphic persistence:} \quad & \mathbb{P}\left(0 < Z_G(x) < 2N_e \mid Z_b(x) = 1\right) \\
& = \mathbb{P}\left(Z_G(x) > 0 \mid Z_b(x) = 1\right) - \mathbb{P}\left(Z_G(x) = 2N_e \mid Z_b(x) = 1\right).
\end{aligned}
$$

As $G - b \to \infty$, the neutral process is eventually absorbed at loss or fixation, and the probability of polymorphic persistence approaches zero. Let $Z_\infty(x)$ denote the eventual junction-carrier count. Since $Z_\infty(x) = 2N_e$ upon fixation and $Z_\infty(x) = 0$ upon loss,

$$
\mathbb{E}\left[Z_\infty(x) \mid Z_b(x) = 1\right] = 2N_e \, \mathbb{P}\left(Z_\infty(x) = 2N_e \mid Z_b(x) = 1\right).
$$

The expected junction-carrier count remains one under neutral transmission, giving

$$
\mathbb{P}\left(Z_\infty(x) = 2N_e \mid Z_b(x) = 1\right) = \frac{1}{2N_e}.
$$

The complementary probability of eventual loss is therefore

$$
\mathbb{P}\left(Z_\infty(x) = 0 \mid Z_b(x) = 1\right) = 1 - \frac{1}{2N_e}.
$$

#### S1.4 Derivation of the expected among-haplotype variance in focal-junction presence

Consider a focal junction born in generation $b$. Conditional on $Z_G(x)$, the proportion of population haplotypes carrying the junction at sampling is $\frac{Z_G(x)}{2N_e}$. The presence indicator for a randomly selected haplotype therefore has conditional variance

$$\operatorname{Var}\left[Y_G(x) \mid Z_G(x)\right] = \frac{Z_G(x)}{2N_e}\left(1 - \frac{Z_G(x)}{2N_e}\right).$$

Averaging this conditional variance over the distribution of $Z_G(x)$ across replicate populations gives

$$\begin{aligned}
&\mathbb{E}\left[\operatorname{Var}\left(Y_G(x) \mid Z_G(x)\right) \mid Z_b(x) = 1\right] \\
&\qquad = \mathbb{E}\left[\frac{Z_G(x)}{2N_e}\left(1 - \frac{Z_G(x)}{2N_e}\right)\middle| Z_b(x) = 1\right] \\
&\qquad = \frac{1}{2N_e}\mathbb{E}\left[Z_G(x) \mid Z_b(x) = 1\right] - \frac{1}{(2N_e)^2}\mathbb{E}\left[Z_G(x)^2 \mid Z_b(x) = 1\right].
\end{aligned}$$

The second moment of $Z_G(x)$ can be expressed in terms of its variance and expectation:

$$\begin{aligned}
\mathbb{E}\left[Z_G(x)^2 \mid Z_b(x) = 1\right] &= \operatorname{Var}\left[Z_G(x) \mid Z_b(x) = 1\right] \\
&\quad + \left(\mathbb{E}\left[Z_G(x) \mid Z_b(x) = 1\right]\right)^2.
\end{aligned}$$

From the expectation and variance derived in the main text,

$$\mathbb{E}\left[Z_G(x) \mid Z_b(x) = 1\right] = 1$$

and

$$\operatorname{Var}\left[Z_G(x) \mid Z_b(x) = 1\right] = (2N_e - 1)\left[1 - \left(1 - \frac{1}{2N_e}\right)^{G-b}\right].$$

Substituting these results into the expression for the second moment gives

$$\mathbb{E}\left[Z_G(x)^2 \mid Z_b(x) = 1\right] = (2N_e - 1)\left[1 - \left(1 - \frac{1}{2N_e}\right)^{G-b}\right] + 1.$$

The expected among-haplotype variance in focal-junction presence is therefore

$$
\begin{aligned}
&\mathbb{E}\left[\mathrm{Var}\left(Y_G(x) \mid Z_G(x)\right) \mid Z_b(x) = 1\right] \\
&\qquad = \frac{1}{2N_e} - \frac{1}{(2N_e)^2} \left\{ (2N_e - 1) \left[ 1 - \left( 1 - \frac{1}{2N_e} \right)^{G-b} \right] + 1 \right\} \\
&\qquad = \frac{2N_e - 1}{(2N_e)^2} \left( 1 - \frac{1}{2N_e} \right)^{G-b}.
\end{aligned}
$$

This result gives the expected contribution of a focal junction born in generation $b$ to among-haplotype variance in junction presence at sampling.

#### S1.5 Derivation of the one-generation linkage disequilibrium transition

We derive the one-generation transition for expected linkage disequilibrium (LD) between two focal junctions, conditional on the realized population in the preceding generation. The derivation applies to both positive and negative LD, regardless of how the junctions initially formed.

Let $f_{1,g-1}$ and $f_{2,g-1}$ denote the frequencies of the junctions at $x_1$ and $x_2$, respectively, and let $f_{12,g-1}$ denote their joint frequency. Thus,

$$
f_{1,g-1} = \frac{Z_{g-1}(x_1)}{2N_e}, \qquad f_{2,g-1} = \frac{Z_{g-1}(x_2)}{2N_e}, \qquad f_{12,g-1} = \frac{Z_{g-1}(x_1, x_2)}{2N_e}.
$$

Their LD is therefore

$$
D_{g-1}(x_1, x_2) = f_{12,g-1} - f_{1,g-1} f_{2,g-1}.
$$

Let $c(x_1, x_2)$ denote the recombination fraction between the focal positions, and let $f^*_{12,g}$ denote their expected joint frequency after recombination but before sampling into generation $g$. Then,

$$
f^*_{12,g} = \left[1 - c(x_1, x_2)\right] f_{12,g-1} + c(x_1, x_2) f_{1,g-1} f_{2,g-1}.
$$

Recombination leaves the marginal frequencies unchanged. The LD after recombination, $D^*_g(x_1, x_2)$, is therefore

$$
\begin{aligned}
D_g^*(x_1, x_2) &= f_{12,g}^* - f_{1,g-1} f_{2,g-1} \\
&= [1 - c(x_1, x_2)] \, f_{12,g-1} + c(x_1, x_2) f_{1,g-1} f_{2,g-1} - f_{1,g-1} f_{2,g-1} \\
&= [1 - c(x_1, x_2)] \, (f_{12,g-1} - f_{1,g-1} f_{2,g-1}) \\
&= [1 - c(x_1, x_2)] \, D_{g-1}(x_1, x_2).
\end{aligned}
$$

Generation $g$ is formed by independently sampling $2N_e$ haplotypes from the transmission pool. We denote the resulting marginal frequencies by $f_{1,g}$, $f_{2,g}$, and their joint frequency by $f_{12,g}$. The expected joint frequency is

$$
\mathbb{E}\left[f_{12,g} \mid \mathcal{P}_{g-1}\right] = f_{12,g}^*.
$$

When calculating the product $f_{1,g} f_{2,g}$, a fraction $\frac{1}{2N_e}$ of the terms involve both junction states on the same sampled haplotype, while the remaining fraction $1 - \frac{1}{2N_e}$ involves two independently sampled haplotypes. Therefore,

$$
\mathbb{E}\left[f_{1,g} f_{2,g} \mid \mathcal{P}_{g-1}\right] = \frac{1}{2N_e} f_{12,g}^* + \left(1 - \frac{1}{2N_e}\right) f_{1,g-1} f_{2,g-1}.
$$

The expected LD in generation $g$ is consequently

$$
\begin{aligned}
&\mathbb{E}\left[D_g(x_1, x_2) \mid \mathcal{P}_{g-1}\right] \\
&= \mathbb{E}\left[f_{12,g} - f_{1,g} f_{2,g} \mid \mathcal{P}_{g-1}\right] \\
&= f_{12,g}^* - \frac{1}{2N_e} f_{12,g}^* - \left(1 - \frac{1}{2N_e}\right) f_{1,g-1} f_{2,g-1} \\
&= \left(1 - \frac{1}{2N_e}\right) \left(f_{12,g}^* - f_{1,g-1} f_{2,g-1}\right) \\
&= \left(1 - \frac{1}{2N_e}\right) D_g^*(x_1, x_2) \\
&= \left(1 - \frac{1}{2N_e}\right) [1 - c(x_1, x_2)] \, D_{g-1}(x_1, x_2).
\end{aligned}
$$

Thus, recombination and finite-population sampling scale expected LD by factors of $1 - c(x_1, x_2)$ and $1 - \frac{1}{2N_e}$, respectively. These processes both reduce the magnitude of expected LD, moving it closer to zero, regardless of its initial sign.

### Supplemental Material and Methods

#### Quantifying ancestry switches via tree sequence outputs

**Algorithm S1:** Reconstruction and tracking of ancestry junctions from tree sequences

**Input:** Tree sequence with remembered source and admixed haplotypes; genomic segment $[0, L)$

**Output:** Position, birth generation, and carrier trajectory of each junction

```
Label source haplotypes as ancestry a_1 or a_2 according to their population
Reconstruct local ancestry in admixed generations preceding the first junction-birth cohort
for each generation g = 0, ..., G do
    // Reconstruct local ancestry
    for each admixed haplotype h do
        identify parental haplotypes contributing each genomic interval using tree-sequence edges
        copy parental ancestry across the inherited intervals
        merge adjacent intervals with the same ancestry into ancestry tracts
    // Identify junction births
    if g = 0 then
        treat each ancestry-tract boundary as a newly formed junction
    else
        for each boundary x between intervals inherited from different parental haplotypes do
            compare ancestry immediately to the left and right of x
            if ancestry changes across x then
                record a new junction at x
    Assign each new junction a unique identifier and record its position, birth generation, and founding haplotype
    // Track junction transmission
    Propagate existing junctions to descendants that inherit both sides of the junction from the same carrier haplotype
    for each junction at position x do
        record Z_g(x) as the number of carrier haplotypes
return Junction birth records and Z_g(x) trajectories
```

### Supplemental Figures

#### Covariance between ancestry junctions

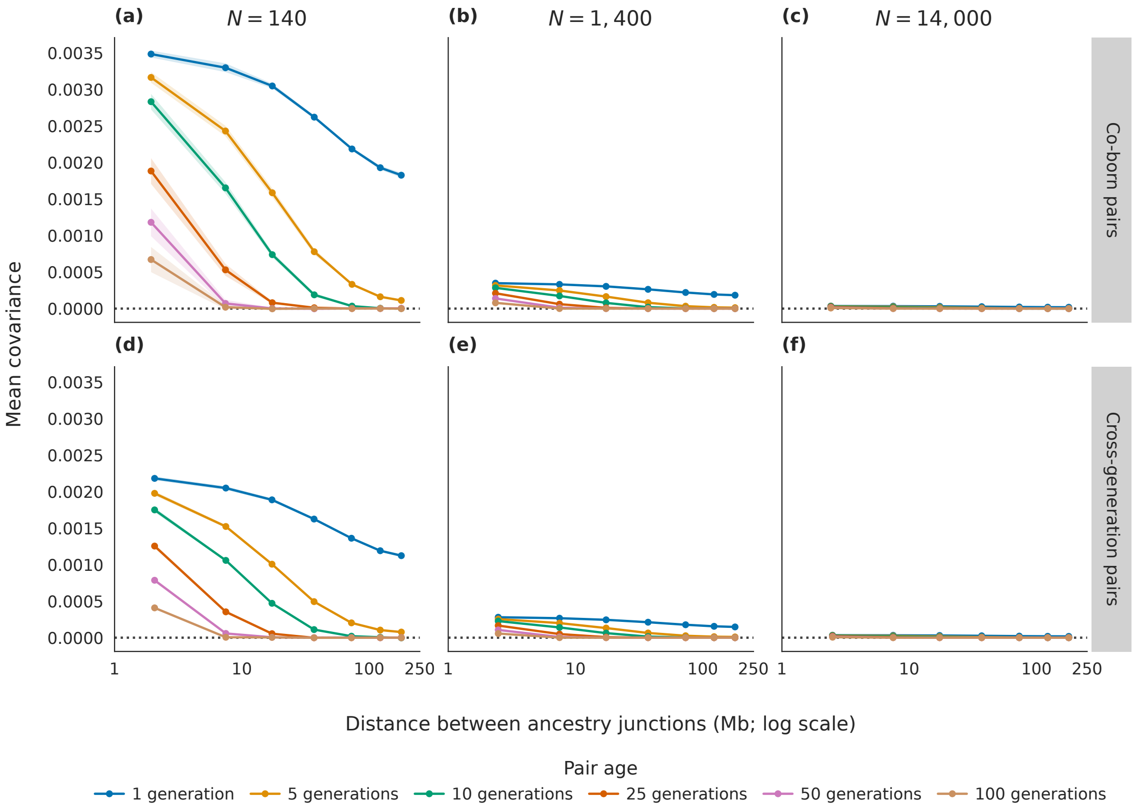


Figure S1: Mean covariance between ancestry junction pairs as a function of genomic distance and pair age across three population sizes ($N = 140$; $1,400$; and $14,000$). For each distance bin, we calculate the mean covariance between junction pairs at a given age (see *Methods*) and average across ten independent simulation replicates. Panels (a–c) show co-born pairs, and panels (d–f) show cross-generation pairs. Colors indicate pair age, which we measure from the formation of both junctions for co-born pairs and from the formation of the younger junction for cross-generation pairs. We plot each estimate at the median of replicate-specific median distances within the corresponding distance bin, with shaded regions indicating 95% confidence intervals. The horizontal dotted line at zero indicates the absence of net covariance among the pairs within a distance bin.

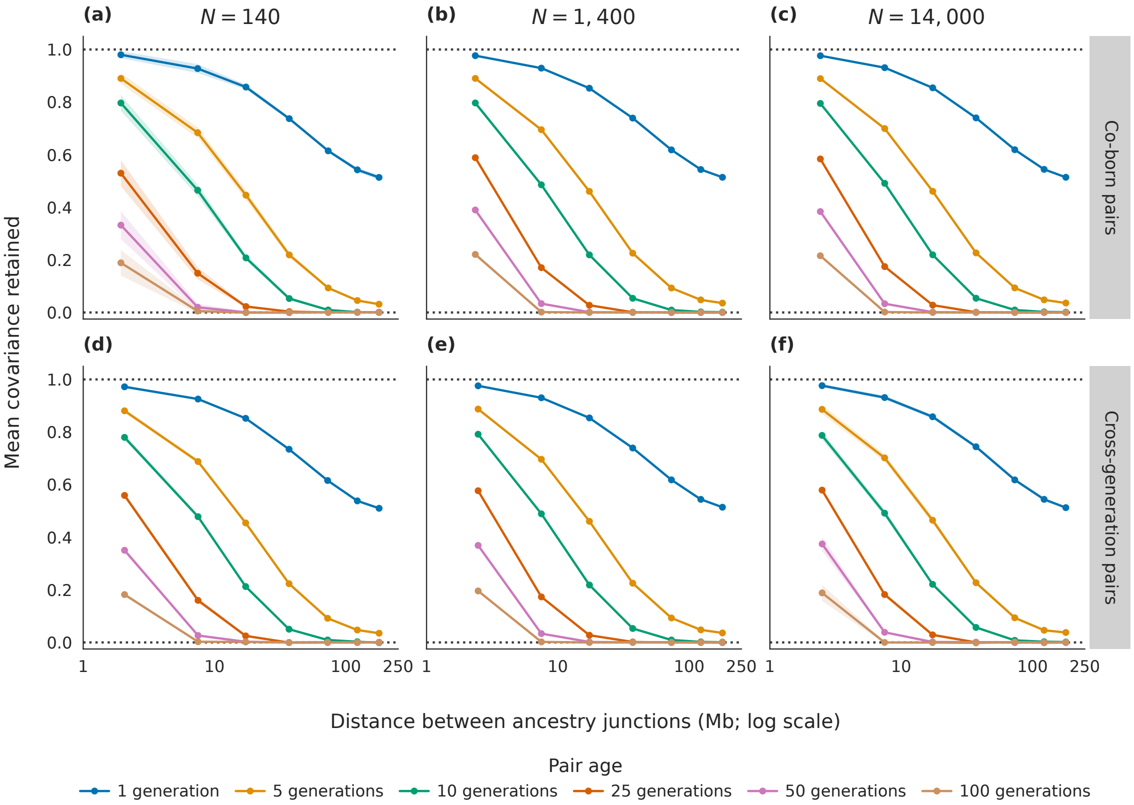


Figure S2: Proportion of initial covariance retained between ancestry junction pairs as a function of genomic distance and pair age across three population sizes ($N = 140$; $1,400$; and $14,000$). For each distance bin, we calculate the covariance remaining at a given pair age relative to the initial covariance (see *Methods*) and average across ten independent simulation replicates. Panels (a–c) show co-born pairs, and panels (d–f) show cross-generation pairs. Colors indicate pair age, which we measure from the formation of both junctions for co-born pairs and from the formation of the younger junction for cross-generation pairs. We plot each estimate at the median of replicate-specific median distances within the corresponding distance bin, with shaded regions indicating 95% confidence intervals. Horizontal dotted lines at one and zero denote complete retention and loss of initial covariance, respectively.

86

### Junction-count variance

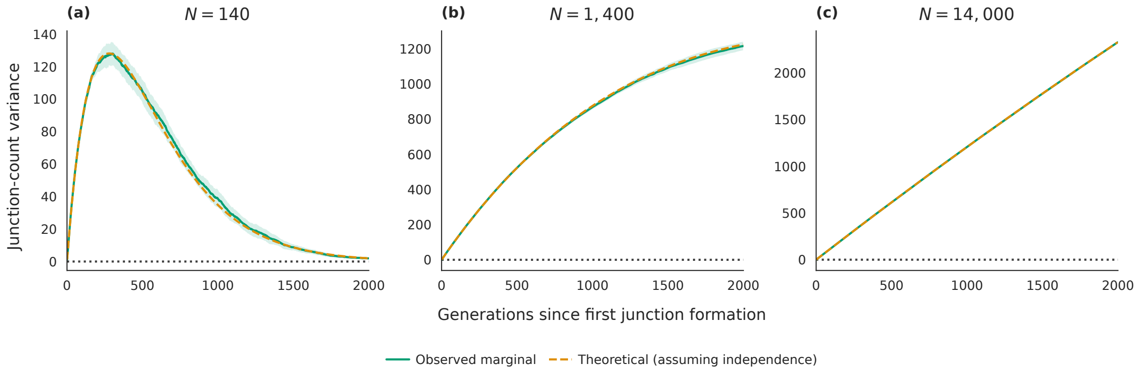



Figure S3: Comparison of observed marginal junction-count variance and theoretical expectations under the assumption of independence. For each generation, we summed the marginal variance of individual ancestry junctions across population haplotypes and averaged the values across ten independent simulation replicates (solid green line). The dashed orange line shows the theoretical expectation given by Equation 8. Panels (a), (b), and (c) correspond to population sizes of $N = 140$; $1,400$; and $14,000$, respectively. Shaded regions indicate 95% confidence intervals around the mean across replicates.

### Contribution of net covariance to junction-count variance

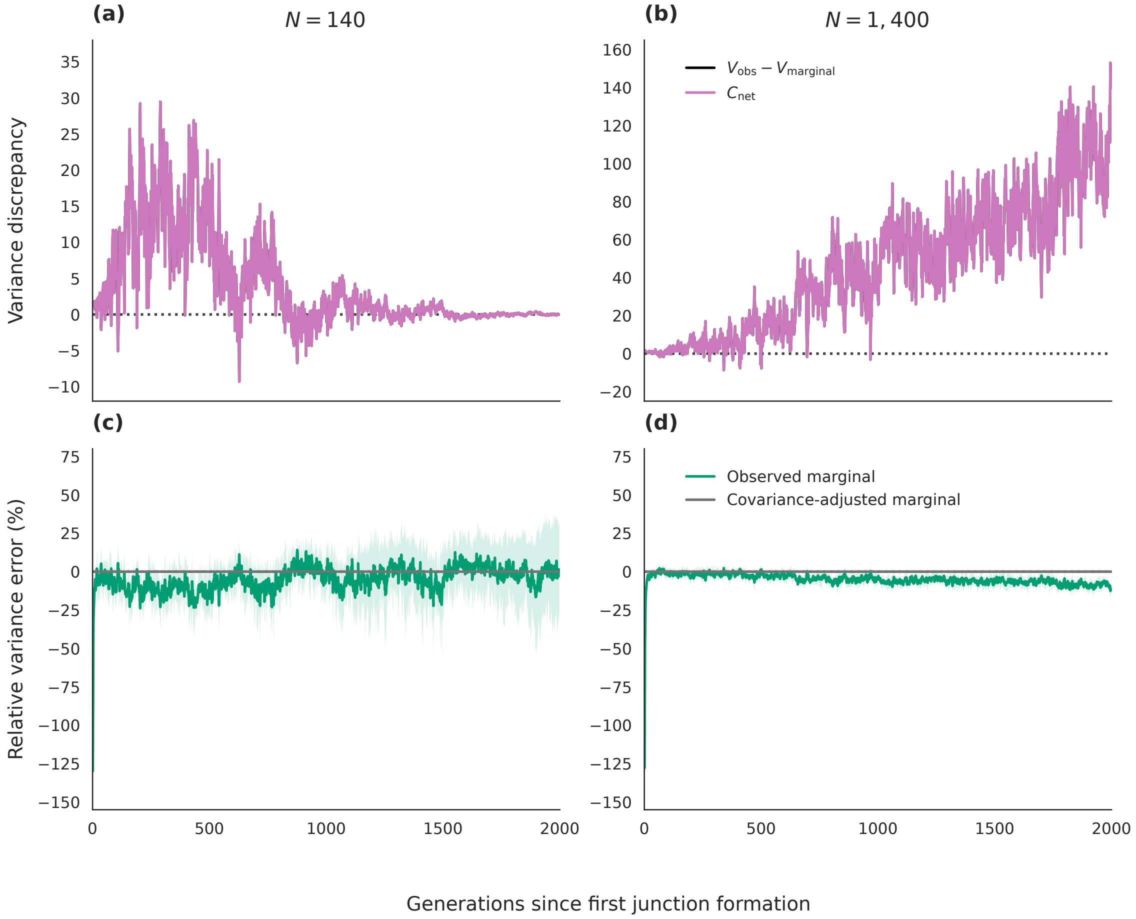


Figure S4: Net covariance accounts for the difference between observed total and marginal junction-count variance. Panels (a) and (b) compare the observed variance discrepancy ($V_{\text{obs}} - V_{\text{marginal}}$) with net covariance ($C_{\text{net}}$) obtained from the simulations. Panels (c) and (d) show the signed relative error before incorporating net covariance, calculated as $100 \times \frac{V_{\text{marginal}} - V_{\text{obs}}}{V_{\text{theory}}}$, and after incorporating net covariance, calculated as $100 \times \frac{(V_{\text{marginal}} + C_{\text{net}}) - V_{\text{obs}}}{V_{\text{theory}}}$. Negative and positive values indicate underestimation and overestimation, respectively. Lines represent means across ten independent simulation replicates, with shaded regions in panels (c) and (d) indicating 95% confidence intervals. The left and right columns correspond to population sizes of $N = 140$ and $1,400$, respectively. Horizontal dotted lines indicate zero discrepancy or error.

### When we can safely assume independence

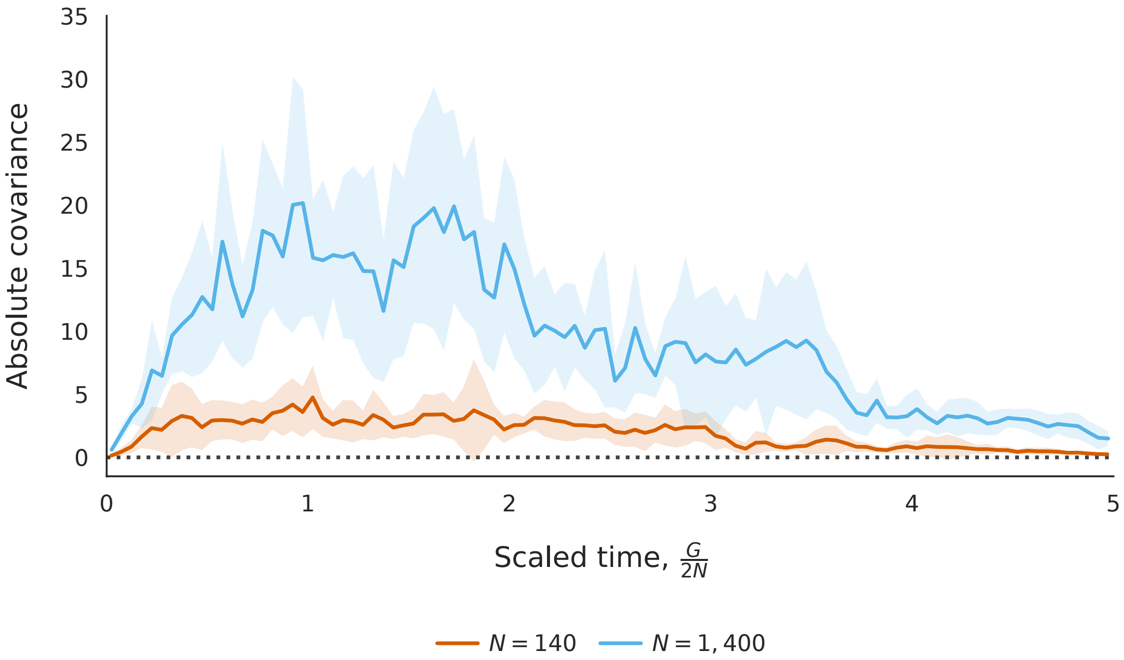


Figure S5: Absolute net covariance across population sizes and evolutionary timescales. Absolute covariance was calculated as $\overline{|C_{\text{net}}|}$, where $\overline{|C_{\text{net}}|}$ represents the mean absolute net covariance. Time is scaled by population size as $\frac{G}{2N}$, allowing comparison across equivalent evolutionary timescales. Lines represent means across ten independent replicates from the 25 Mb simulations, with orange and blue corresponding to $N = 140$ and $N = 1,400$, respectively. Shaded regions indicate 95% confidence intervals. The horizontal dotted line indicates zero covariance.

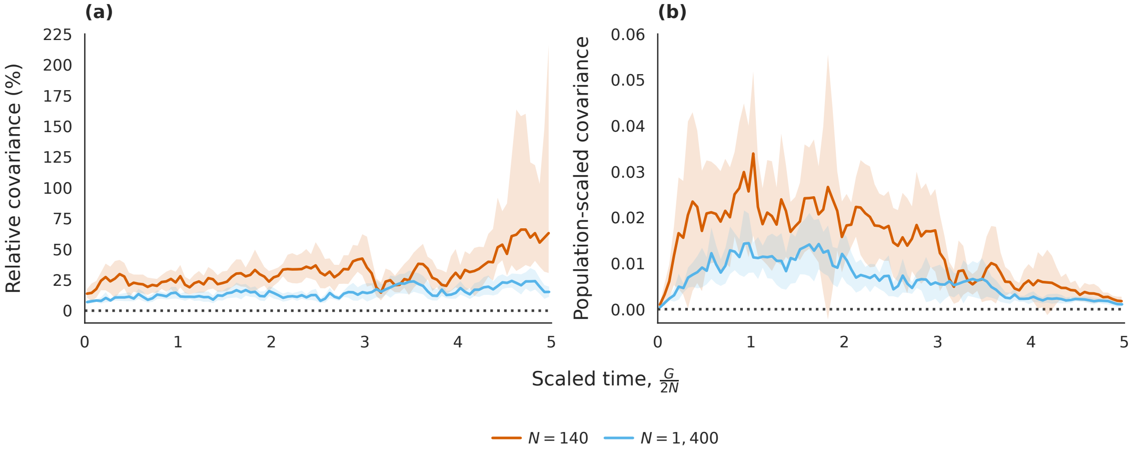


Figure S6: The contribution of net covariance to junction-count variance differs across population sizes and evolutionary timescales. Panel (a) shows relative covariance, calculated as $100 \times \frac{\overline{|C_{\text{net}}|}}{\overline{V_{\text{obs}}}}$, where $\overline{|C_{\text{net}}|}$ is the mean absolute net covariance and $\overline{V_{\text{obs}}}$ is the mean observed total variance. Panel (b) shows population-scaled covariance, calculated as $\frac{\overline{|C_{\text{net}}|}}{N}$. Time is scaled by population size as $\frac{G}{2N}$, allowing comparison across equivalent evolutionary timescales. Lines represent means across ten independent replicates from the 25 Mb simulations, with orange and blue corresponding to $N = 140$ and $N = 1,400$, respectively. Shaded regions indicate 95% confidence intervals. Horizontal dotted lines indicate zero.
